# A DUX4-driven cleavage-stage program is re-expressed at low level in embryonal pediatric brain tumors

**DOI:** 10.64898/2026.12.14.773844

**Authors:** James Nguyen, Andy Madrid, Benjamin Tycko, George J. Kaptain

## Abstract

**Background:** Human zygotic genome activation switches on a set of DUX4-driven genes for only a few days of life. We asked whether pediatric brain tumors reuse this program, and which ones.

**Methods:** We scored a five-gene program (ZSCAN4, LEUTX, TRIM43, MBD3L2, RFPL4B) in 2,522 pediatric brain tumor tissue samples (Children’s Brain Tumor Network), against human embryos, brain across development, and adult tissues. Specificity was tested with adjusted regression, 1,000 expression-matched decoy gene sets, read-level checks, and a genome-wide comparison controlled by label shuffling.

**Results:** The program was on in all 4- and 8-cell blastomeres and off in blastocysts, embryonic stem cells and all normal brain. At least three of the five genes were detected in 52.7% of atypical teratoid/rhabdoid tumors (ATRT) and 37–43% of Group 3/4 medulloblastoma, versus 5.8% of gliomas (ATRT adjusted OR 19.4, 95% CI 11.8–31.9); no decoy set reproduced the gap (0/1,000). Expression was low; a stricter cutoff sharpened the contrast (30.1% vs 0.7%). Three genes were confirmed at read level. Genome-wide, program-on tumors also raised other DUX4 target genes beyond all 200 label shuffles, while little else differed. Within ATRT, the program marked the MYC and TYR subtypes (15/16 and 11/12) but rarely SHH (3/18). It was not explained by MYC, DUX4 level, SMARCB1 restoration or promoter methylation.

**Conclusions:** Embryonal brain tumors re-express at low level a DUX4-driven cleavage-stage program that is otherwise silent from the blastocyst onward. The ATRT subtype split kept its direction in an independent cohort but failed its pre-specified replication test.

**Key points:**

- An embryo program from the 4-to-8-cell stage returns in many embryonal brain tumors.
- Tumors carrying it also switch on other DUX4 targets, and little else changes.
- An ATRT subtype difference held its direction but failed its pre-set replication.

**Importance of the study:** Embryonal brain tumors are usually compared with fetal brain. We show that many reach further back, to a DUX4-driven gene program that normally runs for two to three days after fertilization and is silent in every later tissue we examined. It is detected at low level in about half of ATRT and around 40% of Group 3/4 medulloblastoma. Genome-wide, the tumors that carry it also switch on other DUX4 targets, and the core genes were confirmed at read level. Every claim was tested against controls set in advance, and the results that failed, including an ATRT subtype difference and a Polycomb link, are reported as failures. Standard rhabdoid cell lines do not carry the program, so tumor tissue, protein staining and single-cell profiling are the next tests.

## Introduction

Embryonal tumors of the central nervous system, including atypical teratoid/rhabdoid tumor (ATRT), medulloblastoma and embryonal tumor with multilayered rosettes (ETMR), arise in young children and resemble early neural progenitors. ATRT is driven by loss of SMARCB1, occurs mostly in infants, and divides into MYC, TYR and SHH subtypes by DNA methylation [1]. Group 3 medulloblastoma carries the poorest outlook of the medulloblastoma subgroups [2,3]. How far back in development these tumors reach has been studied mostly against fetal brain.

The earliest program in human development starts days after fertilization. In zygotic genome activation, the embryo first transcribes its own genes, between the 4- and 8-cell stages in humans [4,5]. DUX4 drives a set of cleavage-stage genes at this step, including ZSCAN4, LEUTX, MBD3L2, TRIM43 and RFPL4B, which are silenced again by the blastocyst stage [6–8].

Several of these genes matter in cancer. ZSCAN4 lengthens telomeres in mouse embryonic stem cells [9]. DUX4 is re-expressed in many adult cancers, where it lowers MHC class I presentation [10], and in cancer cell lines it is expressed briefly in a small subset of cells that switch on the cleavage-stage program [11]. Whether pediatric brain tumors reactivate this program, and which tumor types and subtypes do, has not, to our knowledge, been tested against normal reference states.

Here we scored the program across 2,522 pediatric brain tumor samples and placed it against human embryos, the developing and adult brain, and adult tissues. We built controls designed to break the result, measured how strongly the genes are expressed, checked the genes at read level, asked genome-wide what else changes with the program, and report the tests it failed alongside those it passed.

## Materials and methods

### Data sources

All data are public and de-identified; no new patient data were collected. Tumor RNA-seq, clinical and DNA methylation data came from the Children’s Brain Tumor Network through PedcBioPortal (pbta_all) and the OpenPBTA v19 and OpenPedCan v15 releases [12,13]. Normal references were single-cell RNA-seq of human preimplantation embryos (GSE36552) [5], BrainSpan developing and adult brain [14] and GTEx v8 adult tissues [15]. Other datasets were rhabdoid tumor cell lines with SMARCB1 restored (GSE71505, GSE139262) [16,17], a single-nucleus ATRT atlas (GSE283839, GSE283842) [18], a medulloblastoma microarray cohort (GSE85217) [3], the Institut Curie ATRT cohort (GSE241831) [19] and medulloblastoma single-cell RNA-seq (GSE119926) [20]. Supplementary Table S10 lists each dataset with its sample count and use.

### Program definition

The program comprised five genes reported as DUX4 targets and markers of human zygotic genome activation [6–8]: ZSCAN4, LEUTX, TRIM43, MBD3L2 and RFPL4B. A sample was called program-on when at least three were detected. Cutoffs were set per platform: TPM > 0 for tumor RNA-seq; RPKM > 1 for single embryo cells; RPKM > 0.5 for BrainSpan; median TPM > 0.5 for GTEx tissues; counts per million > 1 for cell lines. Tumor rates were also computed at per-gene cutoffs of 0.1, 0.25, 0.5 and 1 TPM. Rates are compared within a source, not across sources.

The portal clinical file lists 4,389 samples, of which 2,608 had RNA-seq values for all five genes. We excluded 83 derived cell lines and 3 samples of unrecorded type, leaving 2,522 tumor tissue samples from 2,108 patients; 17 samples not labeled solid tissue were likewise excluded from the raw-count cohort. Results with cell lines included are reported as a sensitivity analysis. Tumor groups followed CBTN cancer type, with medulloblastoma split by molecular subgroup; gliomas comprised high-grade glioma, low-grade glioma and DIPG.

### Statistical analysis

Rates are shown with Wilson 95% confidence intervals. Logistic regression modeled program status on tumor category in ATRT, Group 3 and Group 4 medulloblastoma and glioma (glioma reference; 1,261 samples after excluding 33 gliomas with no recorded library type), adjusted for RNA library selection, with a sensitivity analysis keeping one sample per patient (1,077 patients; the first-listed sample, without regard to timepoint). Cox models tested overall survival in Group 3/4 medulloblastoma and in ATRT, one sample per patient, with program score (per unit; score = mean of per-gene z-scores of log2[TPM + 1], standardized across all tumor tissue samples) or program status as predictor. MYC was tested by expression tertiles and by comparing WNT with Group 3 medulloblastoma. DUX4 was tested by Spearman correlation within each tumor type with at least 30 samples, pooled by Fisher z weighted by n − 3. Categorical comparisons used Fisher’s exact test. Tests are two-sided unless stated, with significance at p < 0.05; genome-wide and gene-set tests used Benjamini–Hochberg adjusted p < 0.05. No sample size was calculated in advance, because cohort size was fixed by the public release; with 93 ATRT and 985 gliomas of recorded library type, the main comparison had 80% power at two-sided α = 0.05 to detect a program-on rate of 15% against 5.8% (odds ratio about 2.8).

### Matched decoy control

Using the OpenPBTA v19 raw matrices, each signature gene was matched to candidate genes with mean log2 expression within ±10% and dropout rate within ±5 percentage points. Gene families sharing germline or early-embryo expression were excluded (ZSCAN, DUX, MBD3L, RFPL, TRIM43–69, PRAMEF, ZNF280, KHDC1, TPRX, LEUTX, ARGFX, DPRX, TDRD and cancer-testis families). In each of 1,000 draws, one candidate was sampled per signature gene, calls were made with the same rule, and the ATRT–glioma gap was recorded.

Methods for the robustness checks, SMARCB1 re-expression, promoter methylation and immune gene expression are given in the Supplementary Methods.

### Pre-specified rules

Pass/fail rules were written before each test’s data were opened: for the external microarray replication on 6 December 2026, for the SMARCB1 and methylation tests on 8 December, and for the ATRT-subtype replication on 10 December, with an amendment fixing the expression cutoff written the same day, before any independent ATRT cohort was requested. The immune rule was written on 10 December, after the expression file had been checked for structure and before any comparison by program status. The read-level rule was written on 11 December, the genome-wide rule on 12 December and the embryo-set and single-cell rule on 13 December, each before its data were analyzed; the genome-wide rule carries five dated amendments. All rules are reproduced with their dates in the Supplementary Note; they were not registered publicly. Results that failed those rules are reported as failures.

#### ATRT subtype replication

The replication cohort was the Institut Curie series of 49 primary ATRT [19] (GEO GSE241831; poly-A stranded RNA-seq, gene-level TPM as released by the authors, who reprocessed all tumors with one pipeline on hg19). None of these tumors is in CBTN. Subtype was the DKFZ methylation-classifier subgroup in Supplementary Data 1 of that paper; the six tumors without one were excluded from the primary test. A second amendment, written on 11 December 2026 after the sample list and subtype table had been read and before any expression value was opened, fixed the cohort, the label and the secondary analyses (classifier score of 0.9 or more; the authors’ expression-based subgroup; TPM > 0; summed expression). The primary test was the original rule with the amended cutoff: program on if at least three of the five genes exceeded 0.1 TPM, one-sided Fisher exact test of MYC or TYR against SHH with p < 0.05, and an odds ratio of at least 3. Only the five program genes were read from the expression matrix, and the test was run once.

#### Read-level check

The ten primary ATRT of GSE241831 with public raw reads (SRA SRR25779948– SRR25779957; paired-end) were downloaded from the NCBI Sequence Read Archive and aligned to GRCh38 with GENCODE v39 annotation using STAR 2.7.11b, keeping up to 100 alignments per read. Read pairs were counted per gene with featureCounts 2.0.8 (unique pairs only, and with multi-mapped pairs counted fractionally) and per retroelement family over RepeatMasker loci (UCSC hg38). Splice evidence was taken from STAR’s junction table. A rule written on 11 December 2026, before any reads were opened, defined a gene as confirmed if at least two tumors had five or more uniquely mapped pairs on it and at least one tumor had two or more unique reads crossing an annotated junction; as supported at gene-family level if only the gene together with its named copies reached five pairs in two tumors; and otherwise as not supported. Retroelements were tested by one-sided Spearman correlation of MLT2A1 and HERVL-int counts per million mapped pairs with program level, defined from ZSCAN4 and LEUTX unique counts only. The same pipeline and rule were then applied, unchanged, to nine further primary ATRT of this cohort deposited under GSE175891 (the nine ATRT runs of BioProject PRJNA734266, SRR14699807–SRR14699818), reported as a second set; no authors’ expression matrix was used for these.

### Genome-wide comparison

Gene-level RSEM expected counts (OpenPedCan v15, collapsed to gene symbols) were linked to the cohort through biospecimen identifiers in the portal clinical file; 2,094 of the 2,522 tissue samples had counts, and the first-listed sample with counts was used for each patient. The five program genes and their named copies were removed before analysis, and genes with 30 or more reads in at least three samples were kept. Program-on and program-off tumors were compared with PyDESeq2 0.7.0 [21], a Python implementation of DESeq2 [22] (median-of-ratios normalization, Wald test, Benjamini–Hochberg adjustment, significance at adjusted p < 0.05), in three models: ATRT with library preparation as covariate (68 tumors), ATRT with library and methylation subtype (46 tumors with an MYC, TYR or SHH call), and Group 3/4 medulloblastoma with library and subgroup (142 tumors). Over-representation of gene sets among raised and lowered genes was tested separately by one-sided Fisher’s exact test against the expressed genes, with Benjamini–Hochberg adjustment within each library, using Enrichr [23] libraries (GO Biological Process 2023, ChEA 2022 [24], ENCODE TF ChIP-seq 2015 [25] and TRRUST 2019 [26]) and a DUX4 target set (robust DUX4-induced genes in human myoblasts [27]; 167 genes after removing program genes and unmatched identifiers). Hallmark gene sets [28] were tested by preranked GSEA on the Wald statistic with GSEApy [29] and are reported as descriptive only, because gene-set permutation ignores correlation between genes.

A rule written on 12 December 2026, before the comparison was run, fixed the comparisons, the gene sets and two questions (DUX4 targets; Polycomb targets), and required a transcription-factor finding to appear in both tumor types. Five dated amendments, each made before the results it concerns were seen, added the DUX4 set, library preparation as a covariate for the mixed-library release, and a label-shuffle control: in each model, program labels were shuffled 200 times within library and subtype or subgroup, and the full DESeq2 analysis was rerun each time, giving empirical p values ((shuffles at least as extreme + 1)/201) for the number of differentially expressed genes, Polycomb enrichment and the DUX4 set. A result was claimed only if its empirical p was below 0.05. The number of shuffles was set by computing time. The analysis was first piloted on OpenPBTA v19 counts (26 ATRT and 76 medulloblastomas, one library type). Two checks were added after the shuffle results: the DUX4 set’s mean Wald statistic was compared with 10,000 random gene sets matched gene by gene on expression level (20 quantile bins of mean normalized count) and dropout (five bins of the share of tumors with zero counts), and the comparison was repeated for single-copy DUX4 targets, leaving out multi-copy families (PRAMEF, TRIM43–TRIM79, FAM90A, RFPL, ZSCAN4, MBD3L, DUX) and unannotated loci.

#### Embryo-derived gene set and single-cell check

A rule written on 13 December 2026, before either dataset was opened, defined cleavage-specific genes from per-cell RPKM in the embryo data [5] (GSE36552; 124 cells): a median of at least 5 RPKM across 4- and 8-cell blastomeres, a median of at most 1 RPKM in each of the maternal (oocyte, zygote, 2-cell), blastocyst (epiblast, primitive endoderm, trophectoderm) and embryonic stem cell groups, and at least eightfold above the highest of those medians. Blastocyst-specific genes, defined the same way, served as a control. Sets were tested on the genome-wide fits against 10,000 expression- and dropout-matched random sets, and a finding required empirical p < 0.05 in both ATRT and medulloblastoma. In the medulloblastoma single-cell data [20] (GSE119926; released per-cell values; xenografts excluded), a gene was detected in a cell if its value was above 0. Co-detection of two or more program genes was compared, per tumor, with 1,000 permutations of each gene’s detection across that tumor’s cells, and a finding required co-detection above the 99th percentile in at least two Group 3 or Group 4 tumors.

### Software

Python 3.13 (pandas, NumPy, SciPy, statsmodels, lifelines, matplotlib, PyDESeq2 0.7.0, GSEApy 1.3); STAR 2.7.11b and featureCounts 2.0.8 for the read-level check; R for extracting RSEM and methylation matrices.

## Results

### The program marks a two-to-three-day window of human development

In single-cell RNA-seq of 124 cells from human preimplantation embryos [5], the program was off in oocytes (0/3), zygotes (0/3) and 2-cell blastomeres (0/6). It was on in every 4-cell (12/12) and 8-cell (20/20) blastomere and in 15 of 16 morula cells, then off in every blastocyst cell (0/30) and embryonic stem cell (0/34). Expression peaked at the 8-cell stage (median ZSCAN4 573 RPKM; MBD3L2 685 RPKM).

The program stayed silent through brain development. Across 524 BrainSpan samples from 8 post-conception weeks to 40 years [14], no sample had it on and no gene exceeded 0.4 RPKM, including developing cerebellum. In GTEx [15], no adult tissue had three or more genes above 0.5 TPM; testis came closest. Normal adult cerebellum showed faint ZSCAN4 alone (0.5 TPM) without the other four genes (Figure 1).

**Figure 1.**
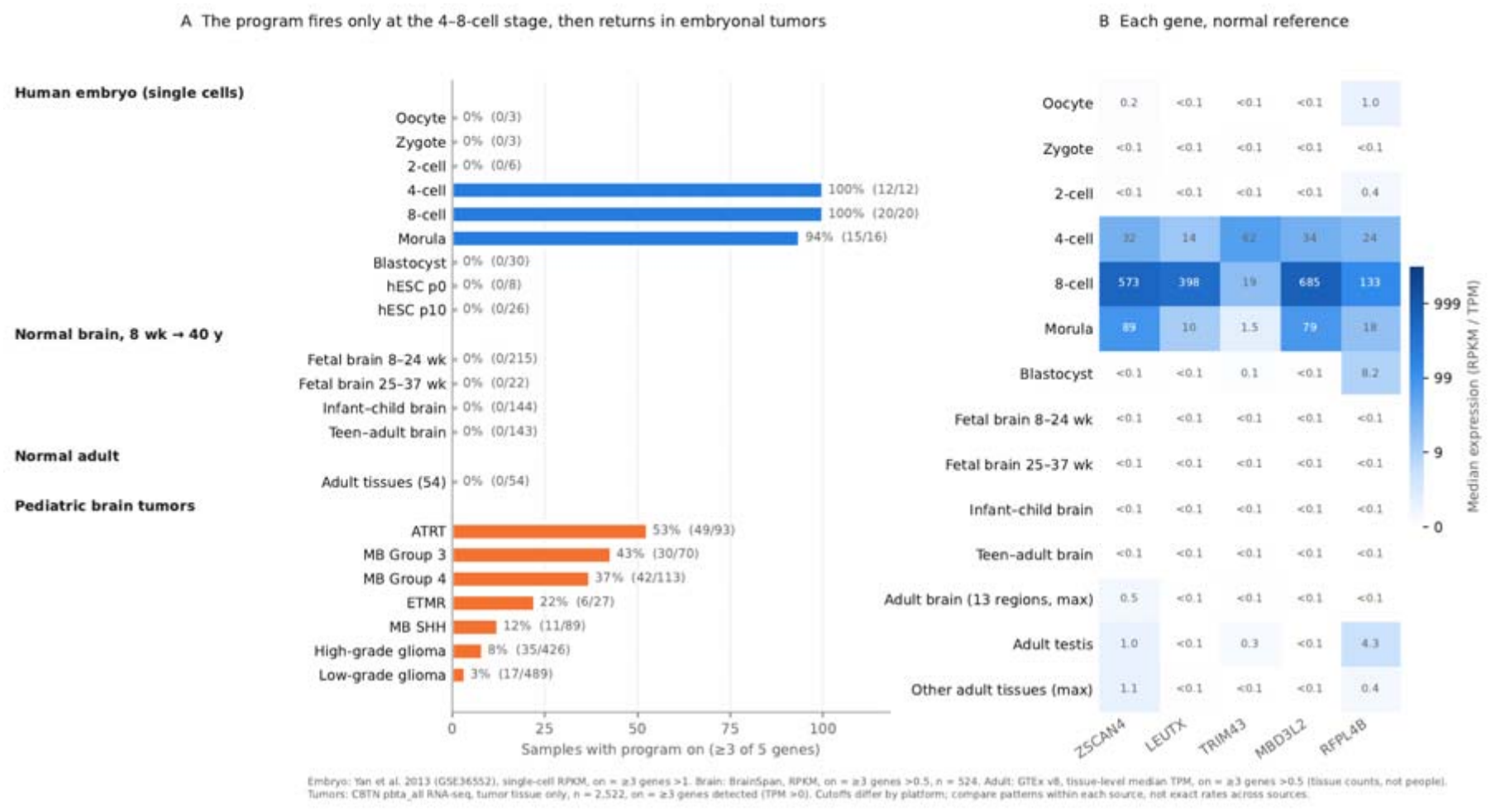
The program is active only from the 4-cell to the morula stage and returns in embryonal tumors. (A) Share of samples with the program on (≥3 of 5 genes) in human preimplantation embryo cells (GSE36552), BrainSpan brain samples (8 post-conception weeks to 40 years), GTEx adult tissues (tissue-level medians) and CBTN tumors. (B) Median expression of each gene across normal reference states. Cutoffs differ by platform (Methods). Alt text: Panel A is a horizontal bar chart of the share of samples with at least three of the five genes detected: 0% in oocyte, zygote and 2-cell embryo cells, 100% at the 4- and 8-cell stages, 94% in morula, 0% in blastocyst and embryonic stem cells, 0% in every brain sample from 8 post-conception weeks to 40 years and in all 54 adult tissues, and 53% of ATRT, 43% and 37% of Group 3 and Group 4 medulloblastoma, 22% of ETMR, 12% of SHH medulloblastoma, 8% of high-grade glioma and 3% of low-grade glioma. Panel B is a heat map of median expression of each gene, high from the 4-cell stage to the morula and near zero elsewhere, except low RFPL4B in blastocyst and testis.

### The program returns selectively in embryonal brain tumors

Across 2,522 tumor tissue samples from 2,108 patients [12], the program was on most often in ATRT (52.7%, 49/93), Group 3 medulloblastoma (42.9%, 30/70) and Group 4 medulloblastoma (37.2%, 42/113). It was rare in gliomas — high-grade glioma 8.2% (35/426), DIPG 6.8% (7/103), low-grade glioma 3.5% (17/489) — and absent in schwannoma (0/31). The pattern did not follow the embryonal label exactly. Among other embryonal tumors, ETMR (22.2%, 6/27) and WNT medulloblastoma (21.7%, 5/23) were intermediate, while SHH medulloblastoma (12.4%), pineoblastoma (12.1%) and CNS PNET (7.7%) sat nearer glioma levels. Some non-embryonal tumors were also intermediate, including choroid plexus carcinoma and craniopharyngioma. Among tumor types with fewer than 20 samples, germ cell tumors were often positive (germinoma 5/9; non-germinomatous germ cell tumor 4/5), in keeping with the testis signal among normal tissues (Supplementary Table S1).

Adjusted for RNA library preparation, the odds of the program being on versus glioma were 19.4 for ATRT (95% CI 11.8–31.9), 12.7 for Group 3 (7.3–22.0) and 9.5 for Group 4 (5.9–15.2). With one sample per patient (n = 1,077), the ATRT odds ratio was 16.9. The gap was present within each library type, with or without cell lines, and the ATRT rate was similar at diagnosis and at recurrence. Age did not explain the gap. ATRT patients were younger (median 1.5 years, against 9.0 in glioma), but with age added to the model the ATRT odds ratio was 31.1 (95% CI 16.2–59.4), and among samples from children under 5 years the program was on in 45 of 85 ATRT against 12 of 269 gliomas (4.5%). Adding sex, contributing cohort, estimated tumor fraction or sequencing depth did not change the result (with log read depth, ATRT odds ratio 21.9, 95% CI 12.8–37.5; depth itself, p = 0.43) (Figure 2; Supplementary Table S4).

**Figure 2.**
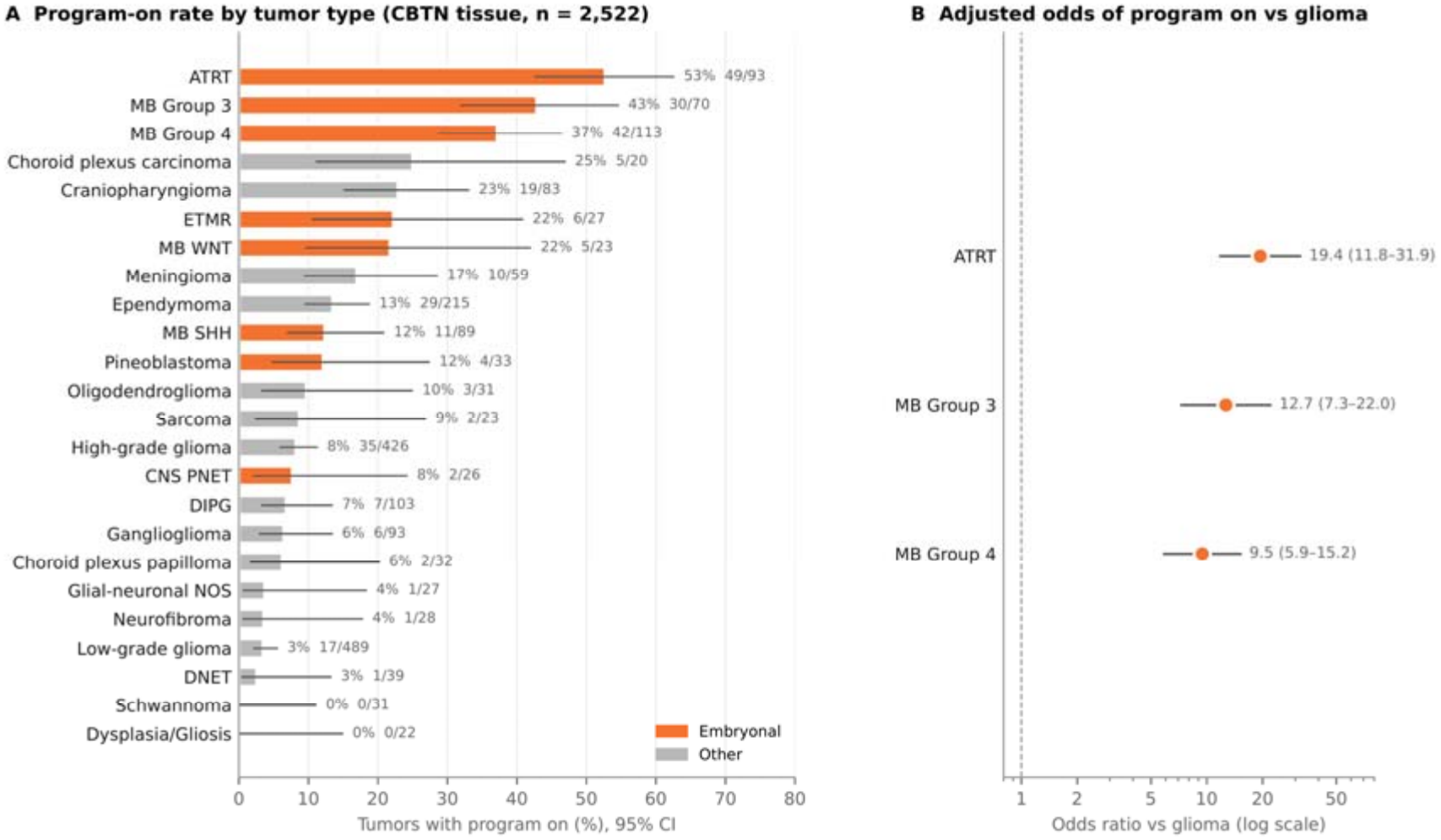
The program returns selectively in embryonal brain tumors. (A) Program-on rate by tumor type, tumor tissue only (n = 2,522), tumor types with ≥20 samples, Wilson 95% CI. (B) Odds of program on versus glioma, adjusted for RNA library preparation. Alt text: Panel A is a horizontal bar chart with 95% confidence intervals of program-on rates for the 25 tumor types with at least 20 samples, highest in ATRT (53%) and Group 3 and Group 4 medulloblastoma (43% and 37%), with embryonal types in orange and others in gray; gliomas range from 3% to 8%. Panel B is a forest plot on a log scale of odds ratios against glioma: ATRT 19.4, Group 3 medulloblastoma 12.7 and Group 4 medulloblastoma 9.5, all with confidence intervals well above 1.

### The pattern survives specificity controls

Rare genes are detected more often in some tumor types than others, so we asked whether any five low-expressed genes would show the same gap. In 1,000 random five-gene sets, each gene matched to a signature gene on mean expression and dropout rate, the ATRT–glioma gap averaged 2 percentage points (maximum 39). None reached the observed 46 points (0/1,000; empirical p < 0.001).

Re-deriving program calls from raw RSEM counts (OpenPBTA v19, 1,018 tissue samples after excluding 17 samples not labeled solid tissue) gave the same pattern: 15/30 ATRT (50.0%) and 15/427 gliomas (3.5%). Medulloblastoma subgroups showed the same order with wide uncertainty from small numbers. The two sources share patients, so this checks processing rather than providing an independent cohort (Figure 3).

**Figure 3.**
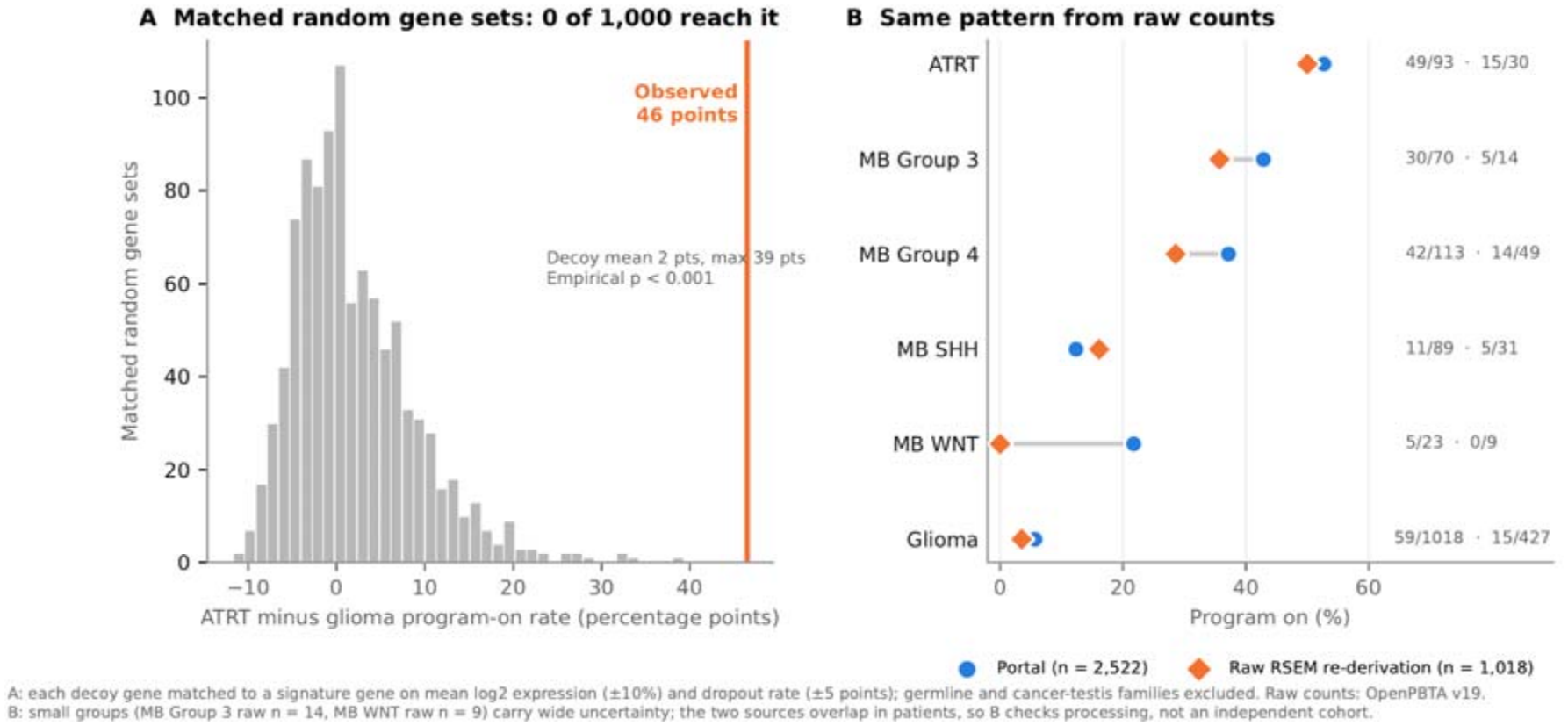
The pattern survives specificity controls. (A) ATRT–glioma gap for 1,000 random five-gene sets matched on expression and dropout (gray) and the observed program (orange). (B) Program-on rates from the portal (n = 2,522) and from raw RSEM counts (n = 1,018); tumor tissue only; the sources share patients. Alt text: Panel A is a histogram of the ATRT-minus-glioma difference in program-on rate for 1,000 matched random five-gene sets, centered near 0 with a maximum of 39 percentage points; a vertical line marks the observed program at 46 points. Panel B is a dot plot comparing program-on rates from the portal and from raw counts for ATRT, the medulloblastoma subgroups and glioma; the two sources give similar rates except in small groups.

No single gene carried the result. Each of the five was detected more often in ATRT than in glioma. With any one gene removed and at least three of the remaining four required, the ATRT rate stayed between 46% and 53% and the glioma rate between 1.4% and 5.2% (adjusted odds ratios 20 to 65). A cutoff-free score, the summed log expression of the five genes, separated ATRT from glioma to a similar degree within poly-A and within rRNA-depleted libraries (area under the curve 0.81 and 0.78) (Supplementary Table S4).

Because three program genes have near-identical copies and detection was low, we checked the genes at read level, under a pre-specified rule, in 19 primary ATRT of the independent Institut Curie cohort with public raw reads [19]: ten tumors (GSE241831), then nine more (GSE175891) analyzed unchanged as a second set. ZSCAN4, TRIM43 and RFPL4B were supported in both sets by uniquely mapped read pairs and by reads crossing their annotated splice junctions (ZSCAN4: five or more unique pairs in 16 of 19 tumors). MBD3L2 was supported only as a gene family (uniquely mapped pairs present, no junction reads), and LEUTX inconsistently (not supported in the first set, narrowly in the second) (Supplementary Table S7). Without LEUTX, requiring three of the remaining four genes, the CBTN results were unchanged: 52.7% of ATRT, 40.0% of Group 3 and 32.7% of Group 4 medulloblastoma against 4.4% of gliomas (ATRT adjusted odds ratio 24.5, 95% CI 14.7–41.0), with the same ATRT subtype split described below.

### Expression is low in most tumors, and the contrast holds at stricter cutoffs

The program call requires only that a gene be detected, so we examined how much was expressed. In program-on tumors the median summed expression of the five genes was 0.98 TPM in ATRT, 0.77 in Group 3 and 0.21 in Group 4 medulloblastoma, far below the 8-cell embryo (median ZSCAN4 573 RPKM). A minority expressed the genes strongly: 8 of 49 program-on ATRT, 3 of 30 Group 3 and 2 of 42 Group 4 tumors reached a summed expression of 5 TPM or more, with single genes up to 201 TPM (Supplementary Table S5).

Raising the per-gene cutoff lowered every rate but widened the gap between tumor types. At TPM > 0.1, the program was on in 30.1% of ATRT (28/93), 20.0% of Group 3 (14/70) and 14.2% of Group 4 (16/113), against 0.7% of gliomas (7/1,018; ATRT vs glioma Fisher p = 4.6 × 10^−26^). The ATRT subtype split described below held at TPM > 0.1 (MYC 10/16, TYR 6/12, SHH 1/18; MYC+TYR vs SHH p = 4.3 × 10^−4^) (Figure 4A–C).

**Figure 4.**
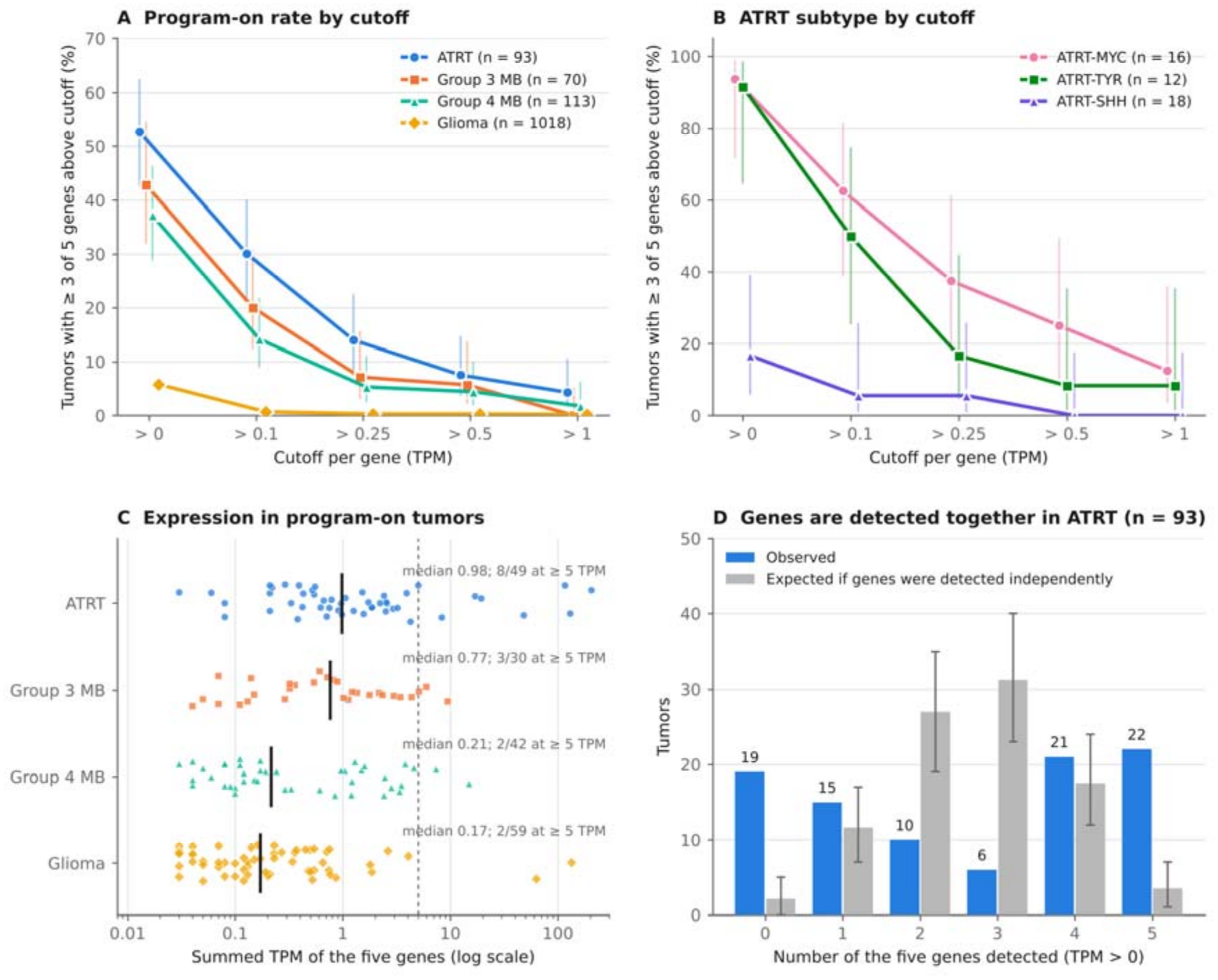
The program is expressed at low level in most tumors, the tumor-type contrast holds at stricter cutoffs, and the five genes are detected together. (A) Share of tumor tissue samples with at least three of five genes above each per-gene cutoff; Wilson 95% CI. (B) The same for ATRT subtypes, one sample per patient. (C) Summed expression of the five genes in program-on tumors; each point is a tumor, black bars are medians, the dashed line marks 5 TPM. (D) Number of the five genes detected per ATRT sample (blue) against the number expected if each gene were detected independently at its observed rate (gray; mean and 95% range of 5,000 permutations within library type). Alt text: Four panels. A and B are line charts of the share of tumors with at least three genes above per-gene cutoffs from 0 to 1 TPM: rates fall as the cutoff rises, ATRT and medulloblastoma stay above glioma, and within ATRT the MYC and TYR subtypes stay above SHH. C is a strip plot on a log scale of summed expression of the five genes in program-on tumors, with medians at or below about 1 TPM and a few tumors above 5 TPM. D is a bar chart of how many of the five genes were detected per ATRT sample, observed against expected under independence; observed counts pile up at 0 and at 4 to 5 genes, more than expected.

The five genes were detected together. If each gene were detected independently at its observed rate, most ATRT would show two or three of the five. Instead the tumors split: 19 of 93 had none and 43 had four or five, against 2 and 21 expected (permutation within library type, p < 0.001 for each). Group 3 and Group 4 medulloblastoma showed the same excess of all-or-none tumors. Within ATRT the expression levels of the five genes were correlated (pairwise Spearman rho 0.44 to 0.79, median 0.55; 80 patients), against a median of 0.15 in glioma. Shared sequencing depth or RNA quality could contribute to co-detection; within ATRT, program-on tumors were sequenced somewhat more deeply (median 58 vs 47 million counted reads; p = 0.015). (Figure 4D; Supplementary Table S4).

### Survival, MYC, DUX4 level, SMARCB1 loss, promoter methylation and MHC class I do not explain the program

#### Survival

The program did not predict overall survival in Group 3/4 medulloblastoma (144 patients, 44 deaths; on vs off hazard ratio 0.82, 95% CI 0.44–1.53) or in ATRT (72 patients, 44 deaths; 1.20, 0.66– 2.20). A weak association of the continuous score in ATRT (p = 0.03) weakened after adjustment for subtype (p = 0.10), and we treat it as unconfirmed.

#### MYC

Program-on rates barely changed across MYC expression tertiles (11%, 12%, 15%). WNT medulloblastoma expressed MYC at the same level as Group 3 (median 46 vs 43 TPM) but carried the program half as often (22% vs 43%).

#### DUX4 level

Across all tumors, DUX4 and program score correlated weakly (rho +0.10). Within tumor type, the pooled correlation across 16 types was −0.004 (95% CI −0.048 to +0.040). One exploratory exception: within ATRT, DUX4 was detected in 82% of program-on tumors (40/49) versus 48% of program-off tumors (21/44; Fisher p < 0.001).

#### SMARCB1

We tested whether restoring SMARCB1 shuts the program off in rhabdoid cell lines [16,17]. Four of six lines (G401, BT16, G402, BT-12) did not express the program at baseline, so the test was uninformative there. In the two that did (TTC549, TM87), SMARCB1 re-expression raised the program score (+1.3 and +3.2 log2) rather than lowering it.

#### DNA methylation

In a pre-specified test, we compared promoter methylation of the program genes in ATRT with matched methylation arrays [13] (28 program-on, 19 program-off; MBD3L2 has no array probe). Promoters stayed heavily methylated in both groups (median beta 0.802 vs 0.800; one-sided p = 0.26), and 84% of matched random promoter sets showed at least as large a drop. Methylation at the DUX4 repeat regions (4q35, 10q26) also did not differ (p = 0.39 and 0.77) (Figure 5; methylation in Supplementary Table S2).

**Figure 5.**
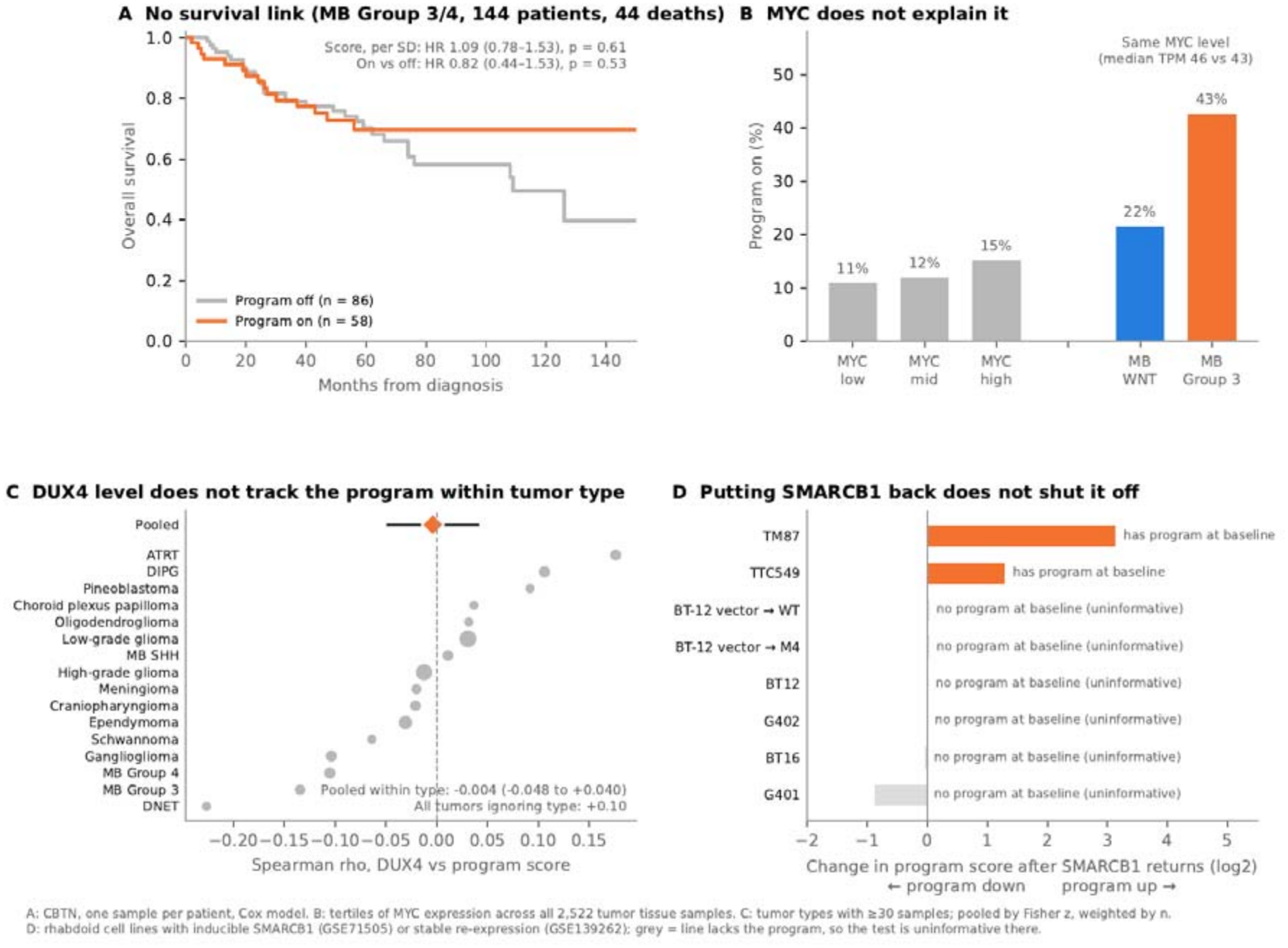
What the program is not explained by. (A) Overall survival in Group 3/4 medulloblastoma, one sample per patient. (B) Program-on rate by MYC tertile, and WNT versus Group 3 medulloblastoma at equal MYC. (C) Within-tumor-type correlation of DUX4 with program score, pooled by Fisher z. (D) Change in program score after SMARCB1 re-expression in rhabdoid lines; gray lines lack the program at baseline. Alt text: Four panels. A is a Kaplan–Meier plot of overall survival in Group 3/4 medulloblastoma with overlapping curves for program-on and program-off tumors. B is a bar chart of program-on rates across low, middle and high MYC tertiles (11%, 12% and 15%) and in WNT and Group 3 medulloblastoma at similar MYC (22% and 43%). C is a dot plot of within-tumor-type Spearman correlations between DUX4 and program score, scattered around 0, with a pooled estimate near 0. D is a bar chart of the change in program score after SMARCB1 restoration in eight rhabdoid lines; the two lines with the program at baseline show increases and the others show no change.

#### MHC class I and T-cell genes

Because DUX4 lowers MHC class I in adult cancers [10], we tested, under a pre-specified rule, whether program-on tumors show lower MHC class I or cytotoxic T-cell gene expression. In 236 patients with ATRT or Group 3/4 medulloblastoma (102 program-on), neither was lower: adjusted for library preparation, the differences were +0.19 standard deviations for MHC class I (95% CI −0.08 to +0.45; one-sided p = 0.92) and +0.11 for the cytotoxic score (−0.15 to +0.37; p = 0.79), and CD274 did not differ. A higher cytotoxic score in program-on ATRT followed subtype, in line with the T-cell infiltration reported for ATRT-MYC [30], and disappeared after adjustment for subtype (Supplementary Table S3).

### Within ATRT, a subtype difference is seen in the discovery cohort but not confirmed

ATRT subtype, assigned by DNA methylation independently of RNA [1,31], accounted for most of the variation within ATRT. With one sample per patient, the program was on in 15 of 16 ATRT-MYC and 11 of 12 ATRT-TYR tumors, but in 3 of 18 ATRT-SHH (MYC+TYR vs SHH, Fisher p = 1.8 × 10^−7^). The split held within poly-A and rRNA-depleted libraries and after adjustment for age (p < 0.001) or sequencing depth (p = 2 × 10^−5^), and four of the five genes followed it individually (detected in 88–100% of MYC/TYR vs 17–56% of SHH tumors). This split emerged from exploratory analysis (Figure 6A; Supplementary Figure S1).

**Figure 6.**
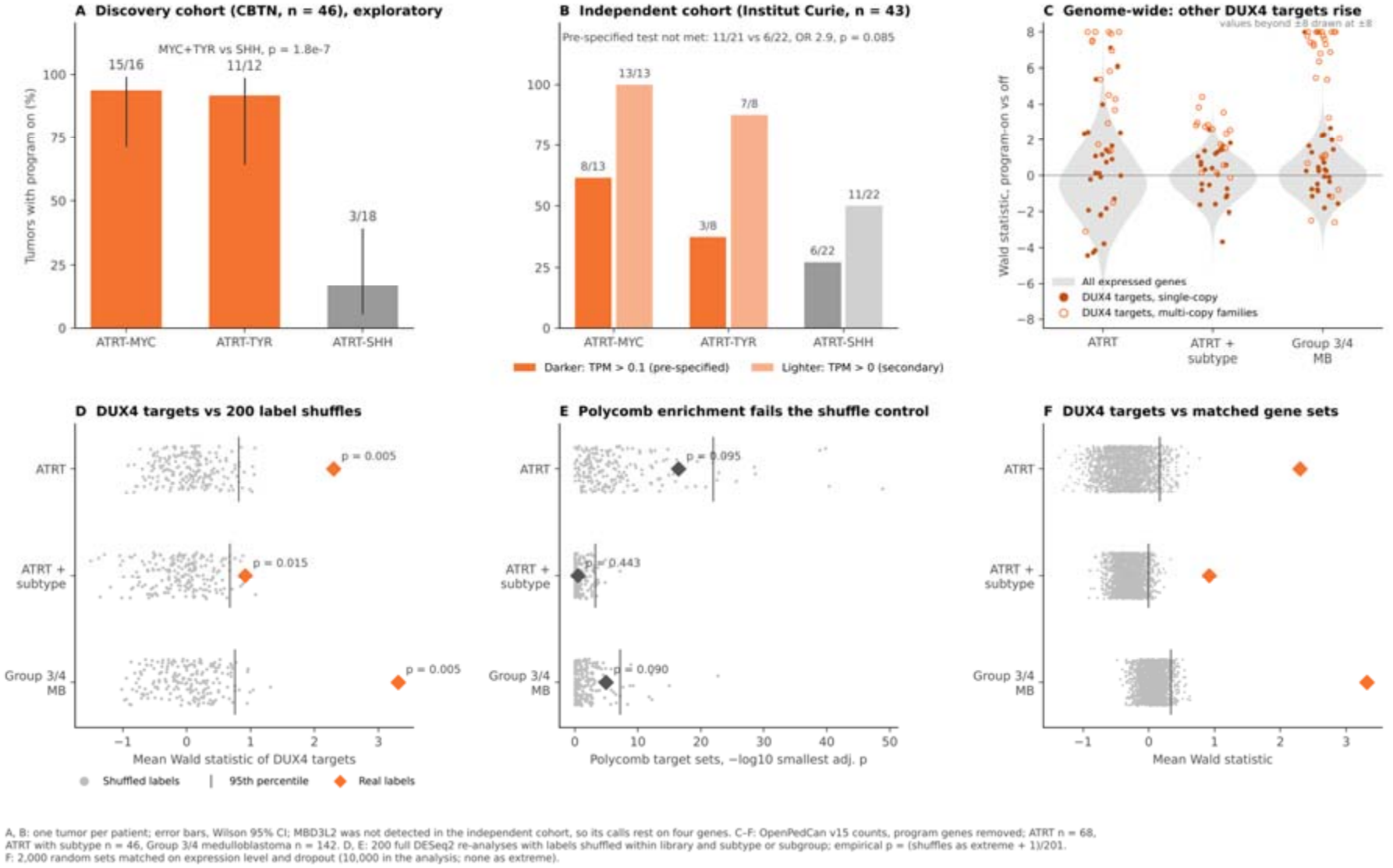
The program reports a wider DUX4 program; the ATRT subtype difference is not confirmed. (A) Discovery cohort: program-on rate by ATRT subtype (DNA-methylation classifier), one sample per patient, Wilson 95% CI; exploratory. (B) Independent cohort (Institut Curie, GSE241831; 43 tumors with a methylation subtype) at the pre-specified cutoff (TPM > 0.1, darker) and at TPM > 0 (lighter); the pre-specified test was not met. (C) Wald statistics, program-on versus off, for all expressed genes (gray) and DUX4 targets (orange; filled, single-copy; open, multi-copy families) in ATRT, ATRT adjusted for subtype, and Group 3/4 medulloblastoma; OpenPedCan v15 counts with the five program genes removed. (D) Mean Wald statistic of the DUX4 targets with real labels (diamond) against 200 full re-analyses with labels shuffled within library and subtype or subgroup (gray); vertical bar, 95th percentile. (E) The same control for Polycomb target sets, which fails in every model. (F) DUX4 targets against random gene sets matched on expression level and dropout. Alt text: Six panels. A is a bar chart of discovery-cohort program-on rates by ATRT subtype: MYC 15 of 16, TYR 11 of 12 and SHH 3 of 18. B shows the same in an independent cohort at two cutoffs, with a smaller difference that did not meet the pre-specified test. C shows violin plots of Wald statistics for all expressed genes, with DUX4 target genes overlaid and shifted upward in ATRT and medulloblastoma. D and E are strip plots comparing real results with 200 label-shuffled re-analyses: the DUX4 targets exceed the shuffles in every model, while Polycomb enrichment falls within the shuffled range. F compares the DUX4 target set with matched random gene sets; the real value lies beyond the random sets in all three models.

We tested the split once in an independent cohort, under a rule fixed before its expression values were opened: 49 primary ATRT from Institut Curie with public RNA-seq [19], of which 43 had a DNA-methylation subtype (22 SHH, 13 MYC, 8 TYR). The pre-specified test was not met. At the pre-specified cutoff (TPM > 0.1) the program was on in 11 of 21 MYC or TYR tumors (52%; MYC 8/13, TYR 3/8) and 6 of 22 SHH tumors (27%), an odds ratio of 2.9 with one-sided Fisher p = 0.085, against required values of 3 or more and below 0.05. The pre-listed secondary analyses pointed the same way: among tumors with a classifier score of 0.9 or more, 9/16 against 3/15 (odds ratio 5.1, p = 0.043); at the discovery cutoff (TPM > 0), 20/21 against 11/22 (p = 0.001); and summed expression was higher in MYC or TYR than in SHH tumors (median 1.74 vs 0.38 TPM; one-sided Mann–Whitney p = 0.007), driven by ATRT-MYC. With the authors’ expression-based grouping, the difference was weaker (p = 0.13). MBD3L2 read zero in every tumor of this cohort, so calls rested on four genes. (Figure 6B; Supplementary Table S6).

### Program-on tumors switch on other DUX4 targets, and little else

Because the program was defined by five chosen genes, we asked genome-wide what else differs in program-on tumors, under a rule written before the comparison was run (Supplementary Note). Using RSEM counts from OpenPedCan v15 for the tissue samples of our cohort (one per patient; 68 ATRT and 142 Group 3/4 medulloblastomas), we compared program-on with program-off tumors by DESeq2 [21,22], adjusting for library preparation and medulloblastoma subgroup, after removing the five program genes and their copies. The pre-specified DUX4 question used the genes induced by DUX4 in human muscle cells [27], less the program genes (167 genes). These DUX4 targets were raised in program-on tumors of both types: 18 of the 45 expressed in ATRT and 22 of 58 in medulloblastoma were among the significantly raised genes (adjusted p 5.6 × 10^−10^ and 1.1 × 10^−33^), led by the PRAMEF, TRIM49 and TRIM51 families, KHDC1L and KDM4E. Because several of these families are multi-copy, like three program genes, we added two checks after the pre-specified analysis. No random gene set matched gene by gene on expression level and dropout shifted as far as the DUX4 targets in any model (0 of 10,000; empirical p < 0.001). The 25 to 28 single-copy DUX4 targets also rose, beyond matched sets in ATRT (p = 0.014) and medulloblastoma (p < 0.001) though not clearly after adjusting for ATRT subtype (p = 0.074), and two of them, KHDC1L and KDM4E, were significantly raised in both tumor types (Figure 6C, F). The effect remained in ATRT after adjusting for subtype (46 tumors), although only one target reached significance on its own (Supplementary Table S8).

DESeq2 calls too many genes in large, varied human cohorts [32], so the rule required every genome-wide claim to beat 200 full re-analyses with program labels shuffled within library and subtype or subgroup. The DUX4 result did so in ATRT and in medulloblastoma (empirical p = 0.005; no shuffle was as extreme) and in subtype-adjusted ATRT (p = 0.015) (Figure 6D). Little else did. Program-on medulloblastomas differed from program-off tumors in no more genes than shuffled labels produced (227 versus a median of 98; p = 0.18), and within ATRT the many differences disappeared once subtype was taken into account (48 versus 69; p = 0.70). Target sets of Polycomb proteins (SUZ12, EZH2 and others) were the only transcription-factor family enriched in both tumor types, but they failed the control in both (empirical p = 0.095 in ATRT and 0.090 in medulloblastoma), because shuffled labels routinely gave similar enrichment; we therefore do not report Polycomb involvement (Figure 6E). A pilot on the smaller OpenPBTA v19 release (26 ATRT and 76 medulloblastomas, one library type) gave the same DUX4 enrichment (Supplementary Table S8).

We then asked whether the tumors re-express the embryo’s own cleavage-stage genes rather than a list from muscle cells. From the embryo single-cell data [5], under a rule written before the tumor tests, 105 genes were specific to the 4- and 8-cell stages, 27 of them also in the muscle DUX4 list. This set rose in program-on tumors beyond all of 10,000 expression-matched random sets in ATRT and in medulloblastoma (empirical p < 0.001 for both), meeting the pre-specified test, but the rise came entirely from the genes it shares with the DUX4 targets, mostly the multi-copy PRAMEF and TRIM49 families. The remaining cleavage-specific genes did not rise (p = 0.14 in ATRT and 0.75 in medulloblastoma), nor did the single-copy ones; a blastocyst-specific control set did not rise in ATRT or medulloblastoma (Supplementary Table S8).

To test whether the genes are co-expressed within cells, we used full-length single-cell RNA-seq of 25 medulloblastomas [20] (7,745 cells; xenografts excluded), analyzed under a pre-specified rule. ZSCAN4 was detected in 2–17% of cells in every tumor, at similar rates in WNT, SHH, Group 3 and Group 4 tumors, whereas LEUTX, TRIM43 and MBD3L2 were each detected in at most about 1% of cells and DUX4 in none. Only 4 of 4,855 Group 3/4 cells carried two or more program genes, and no tumor showed more co-detection than expected from each gene’s own detection rate (0 of 17 Group 3/4 tumors; two required), so the single-cell test was not met (Supplementary Table S9).

## Discussion

A program active for only two to three days of human life, from the 4-cell to the morula stage, is detected again in about half of ATRT and around 40% of Group 3/4 medulloblastoma. It is silent in blastocysts and embryonic stem cells, through fetal and adult brain, and across adult tissues outside faint testis signal.

The level matters as much as the presence. In most positive tumors the five genes together amount to about one transcript per million, on the order of several hundred-fold below the embryo, allowing for different units and platforms. These values fit a small fraction of cells expressing it, as described for DUX4 in cancer cell lines [11], or weak expression across many cells. Single-cell data from medulloblastoma did not settle this: the genes were not found together in any tumor beyond chance, so program-positive cells, if they exist, are rarer than about one in 300. In bulk, detection was all-or-none across the five genes and their levels were correlated in both ATRT cohorts, which points to a shared influence at the level of the sample; without co-expressing cells, we cannot say whether this is one switch within cells. The few tumors with strong expression are the ones in which protein staining and single-cell profiling can show which cells are responsible.

The genome-wide comparison meets the obvious objection to a five-gene score, that the genes were chosen. With the five removed, the genes that rose most consistently in program-on tumors were other DUX4 targets, the PRAMEF, TRIM49 and TRIM51 families among them, in both ATRT and medulloblastoma and after allowing for ATRT subtype. These are gene families that DUX4 switches on in the cleavage-stage embryo [6,8], so the five genes appear to report a wider DUX4 program rather than standing alone. The embryo’s own cleavage-stage genes told the same story: they rose only where they overlap the DUX4 targets, so the tumors appear to re-express the DUX4-driven part of the cleavage-stage program rather than return to an embryo-like state. Beyond those targets, program-on tumors differed little from program-off tumors once DESeq2’s excess of false positives in large human cohorts [32] was controlled by shuffling. The Polycomb enrichment that a standard analysis reported in both tumor types did not survive the same control, a reminder that gene-set enrichment from tumor cohorts needs a null built from the data themselves.

In the discovery cohort the program tracked ATRT subtype: nearly all ATRT-MYC and ATRT-TYR tumors carried it, and most ATRT-SHH tumors did not. If confirmed, this would explain the overall ATRT rate of about half and link the program to a molecular classification already used in diagnosis. In the one independent cohort we could test, the difference had the same direction and was clearest for ATRT-MYC, but it did not meet the test we had set in advance, so the split remains unconfirmed.

DUX4 also activates cleavage-stage retroelements [6], and transposable-element and endogenous-retrovirus transcription has been linked to ATRT subtype [33] and to the immunogenicity of rhabdoid tumors [34]. In the 19 tumors with raw reads, program level did not track the cleavage-stage retroelements MLT2A1 and HERVL in either set, although sets this small have little power (Supplementary Table S7). To our knowledge, expression of the cleavage-stage genes themselves has not been reported in these tumors.

What turns the program on remains open. Nearly all ATRT lose SMARCB1, yet the program is rare in ATRT-SHH, and restoring SMARCB1 in rhabdoid lines did not shut it off; SMARCB1 loss is therefore not sufficient. Promoter methylation did not explain it either: the promoters stay heavily methylated even in program-on tumors. With the low expression level, this fits the program running in rare tumor cells, whose RNA bulk sequencing detects but whose methylation bulk arrays average away; single-nucleus [18] and single-cell data (Supplementary Results 1; Supplementary Table S9) did not find such cells. A transient, subset-restricted DUX4 pulse, as seen in cancer cell lines [11], would also explain why DUX4 level tracks the program so weakly in bulk data.

Two practical points follow. First, the widely used rhabdoid lines (BT16, BT-12, G401, G402) do not express the program, so functional studies need models confirmed to carry it. Second, proteins expressed only in the cleavage-stage embryo and in tumor are candidate tumor-restricted antigens; whether they are presented on tumor cells is untested. DUX4-driven programs can lower MHC class I [10], but program-on tumors did not show lower MHC class I or cytotoxic T-cell gene expression in bulk RNA.

### Limitations

This study measures RNA, not protein, so it does not show what the program does in these tumors. Program calls rest on detection of low-expressed genes, three of which (TRIM43, MBD3L2, RFPL4B), like many of the co-raised DUX4 targets, belong to multi-copy families. Read-level support comes from an independent cohort only, and was weak for LEUTX and gene-family level for MBD3L2; none was possible in the discovery cohort. The genome-wide comparison used the part of the cohort with public counts (68 ATRT and 142 medulloblastomas), its DUX4 target list comes from muscle cells rather than embryos, and it was planned after the five-gene results were known. Sequencing depth did not change the tumor-type contrast, but RNA quality could not be assessed. The pan-tumor result has no independent RNA-seq replication: the one large outside cohort [3] was a microarray measuring two of the five genes near background, and its decoy control failed (Supplementary Results 2; Supplementary Note). The ATRT subtype split is exploratory and failed its pre-specified replication test in the one independent cohort examined (43 tumors), which was processed by a different pipeline and whose primary cutoff was raised by an amendment before the data were opened; the original cutoff would have passed. Because program-positive cells could not be located, the immune comparison cannot exclude MHC class I loss confined to them. Adjustment for age, sex, cohort, tumor fraction and depth was post hoc, and p values are not corrected for the number of exploratory comparisons. The call is noisy for a single sample: among ten ATRT patients with two or more tissue samples, the first two agreed in six. Each limit points to a direct test: a second independent ATRT RNA-seq cohort processed from raw reads, protein staining of tumor sections by subtype, and single-cell profiling of the strongly expressing tumors.

## Supporting information

Supplementary Table S8 (genome-wide results)

Supplementary Material (Supplementary Results, Figure S1, Table S10, Supplementary Methods, Supplementary Note)

## Declarations

### Author contributions

J.N.: Conceptualization, Data curation, Formal analysis, Methodology, Visualization, Writing – original draft. A.M.: Methodology, Writing – review & editing. B.T.: Conceptualization, Writing – review & editing. G.J.K.: Conceptualization, Supervision, Writing – review & editing.

### Ethics approval

This study used only publicly available, de-identified data. Informed consent was obtained by the contributing studies (the Children’s Brain Tumor Network and the other cohorts in Supplementary Table S10) under their own ethics approvals, and no patients were contacted.

Institutional review board review was not required.

### Data availability

All data are public: PedcBioPortal (pbta_all), OpenPBTA and OpenPedCan releases, GEO (GSE36552, GSE71505, GSE139262, GSE283839, GSE283842, GSE85217, GSE119926, GSE241831; raw reads SRA SRR25779948–SRR25779957; GSE175891, raw reads BioProject PRJNA734266), BrainSpan, GTEx v8 and the Enrichr gene-set libraries. Portal addresses: PedcBioPortal (https://pedcbioportal.kidsfirstdrc.org), BrainSpan (https://www.brainspan.org), GTEx (https://gtexportal.org) and GEO (https://www.ncbi.nlm.nih.gov/geo). Derived data supporting the findings are available from the corresponding author on reasonable request.

### Code availability

Analysis code, derived tables and the dated pass/fail rules will be deposited in a public repository with a DOI (Zenodo) before publication; until then they are available from the corresponding author. The written pass/fail rules are provided in the Supplementary Note.

## Acknowledgments

We thank the patients and families who contributed to the Children’s Brain Tumor Network, and the OpenPBTA/OpenPedCan, BrainSpan and GTEx teams, and the Institut Curie investigators, for making these data public. An AI assistant (Claude, Anthropic) was used to help write analysis code, check results and draft text; the authors reviewed all analyses and text and take full responsibility for the content.

