## Supplementary Material (Supplementary Results, Figure S1, Table S10, Supplementary Methods, Supplementary Note) for "A DUX4-driven cleavage-stage program is re-expressed at low level in embryonal pediatric brain tumors"

### Supplementary material: list of items

- **Supplementary Results 1.** Single-nucleus ATRT atlas (GSE283839/GSE283842): detection floor (GAPDH in 55% of nuclei, ZSCAN4 in 0.09%) and tumor-level subtype test (no subtype difference; p = 0.53).
- **Supplementary Results 2.** Medulloblastoma microarray cohort (GSE85217): 2 of 5 genes on the array, near background; decoy control failed (p ≈ 0.2). Not replicated under the pre-specified rule; the cohort is uninformative for this question rather than evidence against it.
- Figure S1. Discovery-cohort ATRT subtype split within poly-A and rRNA-depleted libraries, and the share of tumors with each program gene detected, by subtype.
- **Table S1.** Program-on counts for every tumor type.
- **Table S2.** Promoter and D4Z4 methylation by program status (ATRT).
- **Table S3.** MHC class I, cytotoxic and CD274 expression by program status (primary analysis, library-restricted analysis, ATRT subtype adjustment, gliomas).
- **Table S4.** Robustness checks: per-gene detection, leave-one-gene-out calls, co-detection against independence, gene-gene correlation within ATRT, rates within library type and by sample timepoint, and agreement between repeat samples.
- **Table S5.** The 29 program-on tumors with summed expression of 5 TPM or more, with tumor type, subtype and per-gene TPM.
- **Table S6.** ATRT subtype replication in the Institut Curie cohort (GSE241831): per-tumor subtype labels, classifier score, TPM of the five genes and program call, with the primary and secondary test results.
- **Table S7.** Read-level check in 19 Institut Curie ATRT, in two sets (ten from GSE241831, nine from GSE175891): mapping summary, unique and fractional multi-mapped read pairs for each program gene and its copies, splice-junction reads, and retroelement counts per tumor.
- Table S8. Genome-wide comparison: DESeq2 results for each model, gene-set enrichment among raised and lowered genes, the DUX4 target set, and the label-shuffle control (real result against 200 shuffles), with the OpenPBTA v19 pilot, the expression-matched and single-copy checks, and the embryo-derived cleavage-specific and blastocyst-specific gene sets.
- Table S9. Medulloblastoma single-cell check (GSE119926; 25 tumors): share of cells with each program gene and DUX4 detected, cells with two or more program genes, and the permutation test, per tumor.
- **Supplementary note.** Pass/fail rules for the replication, SMARCB1, methylation, ATRT-subtype (with Amendments 1 and 2), immune, read-level and genome-wide (with Amendments 1–5) tests, with dates and recorded results.

Table S10. Data sources: content, sample counts and use of each public dataset (moved from Methods to keep the main text within six display items).

| Dataset | Content | Use | Ref |
| --- | --- | --- | --- |
| CBTN pbta_all (PedcBioPortal) | RNA-seq TPM (RSEM) and clinical data, 2,522 tumor tissue samples | Main cohort | [12] |
| CBTN pbta_all (PedcBioPortal) | TPM for eight MHC class I, cytotoxic and checkpoint genes, 2,558 samples | Immune analysis | [12] |
| OpenPBTA v19 | Raw RSEM gene matrices, 1,018 tumor tissue biospecimens | Re-derivation, decoy control, genome-wide pilot | [12] |
| OpenPedCan v15 | DNA methylation beta values (450K/EPIC, 2,782 arrays); gene-level RSEM counts; subtype and sample annotation | Methylation, ATRT subtype, genome-wide comparison | [13] |
| GSE36552 | Single-cell RNA-seq, 124 cells, oocyte to embryonic stem cell | Embryo reference | [5] |
| BrainSpan | Bulk RNA-seq (RPKM), 524 brain samples, 8 post-conception weeks to 40 years | Developing brain reference | [14] |
| GTEx v8 | Median TPM per tissue, 54 tissues | Adult tissue reference | [15] |
| GSE71505, GSE139262 | RNA-seq of rhabdoid lines with SMARCB1 restored | SMARCB1 test | [16,17] |
| GSE283839, GSE283842 | Single-nucleus RNA-seq, 19 ATRT | Supplement | [18] |
| GSE85217 | Microarray, 763 medulloblastomas | Supplement | [3] |
| GSE241831 | RNA-seq TPM, 49 primary ATRT (Institut Curie); subtype from Supplementary Data 1 of the paper | ATRT subtype replication | [19] |

### Supplementary Methods

#### Robustness checks

These checks were added after the main analysis and were not pre-specified. Program calls were repeated with each gene removed in turn, requiring at least three of the remaining four, and the adjusted ATRT-versus-glioma odds ratio was recomputed. A cutoff-free score, the sum of log2(TPM + 1) over the five genes, was compared between tumor types by area under the curve, overall and within each library type. To test whether the genes are detected together, each gene's detection calls were permuted independently among tumors of the same type and library type (10,000 permutations), and the observed numbers of tumors with none, and with four or five, of the genes detected were compared with the permuted distribution. Pairwise Spearman correlations of the five genes used one sample per patient. Program-on rates were also tabulated within each library type and by sample timepoint, and agreement of the call was checked between the first two tissue samples of patients with more than one. In further models, age at sample collection (log-transformed), sex, contributing cohort and estimated tumor fraction from the portal clinical file were added as covariates, and the comparison was repeated in samples from children under 5 years. Sequencing depth, taken as the total RSEM expected count of each sample in OpenPedCan v15 (available for 1,078 of the modeled samples), was added as log10 depth.

#### SMARCB1 re-expression

NCBI-generated raw counts were converted to counts per million. Program score was the summed log2(CPM + 1) of the five genes, compared between SMARCB1-restored and control samples (doxycycline-induced vs uninduced; wild-type or patient-mutant SMARCB1 vs empty vector). A line was informative only if at least two genes exceeded 1 CPM at baseline.

#### DNA methylation

Methylation arrays were linked to RNA through the same CBTN tumor sample, one array per sample. Per tumor, promoter beta was the mean of probes annotated TSS1500, TSS200, 5′UTR or first exon of the program genes. Program-on and program-off ATRT were compared by one-sided Mann–Whitney test, with 1,000 random promoter sets matched on mean beta in program-off ATRT (±0.05) as control. ATRT subtype came from the DNA methylation classifier annotation [13,31].

#### Immune gene expression

TPM values for HLA-A, HLA-B, HLA-C, B2M, CD8A, GZMA, PRF1 and CD274 were downloaded from PedcBioPortal (pbta_all; 2,558 samples). Derived cell lines, four samples with failed libraries and 50 samples no longer listed with mRNA data were excluded, and one solid-tissue sample per patient was kept (earliest timepoint). The MHC class I score was the mean log2(TPM + 1) of HLA-A, HLA-B, HLA-C and B2M; the cytotoxic score was the mean of CD8A, GZMA and PRF1. Within ATRT, Group 3 and Group 4 medulloblastoma, each score was regressed on program status and RNA library type; the program coefficient was divided by the residual standard deviation and pooled across the three tumor types by inverse-variance weighting. Tests were one-sided (lower in program-on tumors) at alpha 0.025. The ATRT model was repeated with methylation subtype as a covariate.

### Figure S1

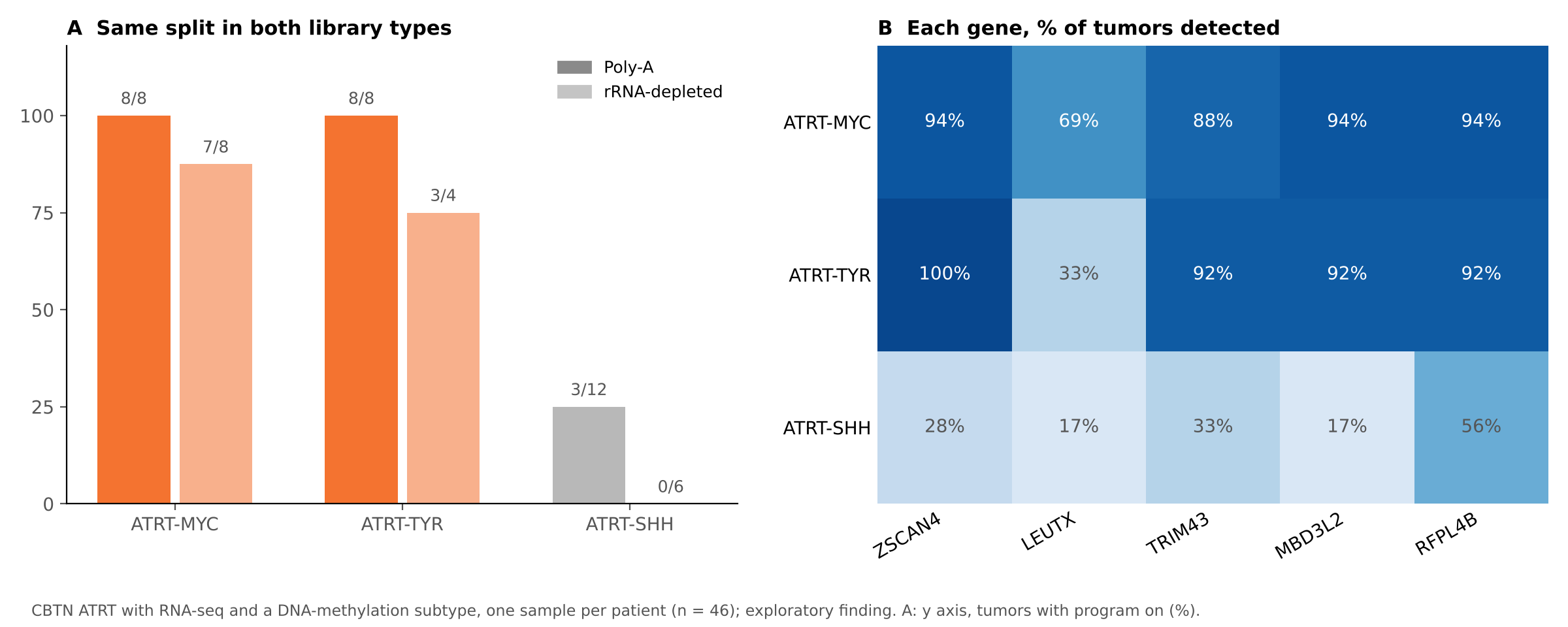

Figure S1. Discovery-cohort ATRT subtype split within poly-A and rRNA-depleted libraries, and per-gene detection by subtype (see list above).

### Supplementary Note: pass/fail rules and their recorded results

Each rule is reproduced as written, with the date recorded in the rule file. Results sections are those recorded in the same files when each test was run. The rules were not registered publicly.

#### 1. External replication in a medulloblastoma microarray cohort (GSE85217)

##### Pre-specified predictions — written 2026-12-06, before any replication data was opened

Signature: ZSCAN4, LEUTX, TRIM43, MBD3L2, RFPL4B

Discovery cohort (CBTN pbta_all, RNA-seq, n = 2,608), program-on rates:

• MB Group 3 43.7% (n=71), MB Group 4 37.2% (n=113), MB WNT 21.7% (n=23), MB SHH 12.2% (n=90)

• ATRT 49.5% (n=101); HGG 8.8%, LGG 3.5%

##### Scoring on arrays (decided in advance)

Arrays have no "zero", so detection-based calling is not used.

• Per gene: z-score across all samples in that cohort (after collapsing probes to gene by max mean).

• Signature score = mean of the available gene z-scores.

• Genes with no specific probe on a platform are reported as missing, not imputed.

• Primary test uses whatever subset of the 5 genes is present; the number used is reported.

##### Cavalli 2017, GSE85217 (Affymetrix HuGene 1.1 ST, n = 763 MB)

P1 (primary). Subgroup order of median score: G3 and G4 above SHH. One-sided Mann-Whitney, (G3+G4) vs SHH, alpha 0.05.

P2. G3 + G4 > WNT > SHH in median score (rank order test; Jonckheere-Terpstra across SHH < WNT < G3/G4).

P3. Same matched-decoy control as discovery: 1,000 random 5-gene sets matched on mean and variance; observed (G3+G4) − SHH gap should exceed >= 95% of decoys.

Failure condition: if P1 fails, the medulloblastoma subgroup pattern does not replicate and will be reported as such.

##### GSE70678 (Affymetrix U133 Plus 2.0, n = 49 ATRT)

No cross-tumor control on this platform, so this cohort cannot test ATRT vs glioma.

P4. Within ATRT, subgroup differences (MYC / TYR / SHH) are NOT expected — the discovery single-nucleus tumor-level test was null (p = 0.53). Reported as a consistency check only.

##### What would count as replication

P1 and P3 both pass. P2 is supportive. Nothing else is claimed from these cohorts.

##### RESULTS — Cavalli GSE85217, run 2026-12-06 (after the predictions above were written)

Gene coverage on GPL22286: ZSCAN4 and RFPL4B only. LEUTX, TRIM43, MBD3L2 have no probe. Score = mean z of 2 genes.

Both genes sit near array background: ZSCAN4 at the 4th percentile of all genes, RFPL4B at the 13th.

P1 PASS (as stated): G3+G4 > SHH, one-sided MWU p = 1.7e-13 (ZSCAN4 alone p = 2.5e-10; RFPL4B alone p = 3.7e-08).

P2 FAIL on order: observed WNT < SHH < G3/G4. Predicted SHH < WNT < G3/G4.

P3 FAIL: 174-216 per 1,000 matched decoys reach the observed gap (empirical p ~0.17-0.22 across three match widths).

Context: 31.6% of ALL genes on the array show a G3/G4-minus-SHH gap at least this large (30.1% of low-expressed genes).

Verdict by the pre-specified rule (P1 AND P3): NOT REPLICATED in this cohort.

The G3/G4 > SHH difference is real but is shared by about a third of the genome, so it is not specific to the program.

Most likely reason: microarray cannot see genes this close to background, and 3 of 5 genes are absent. This makes the cohort

uninformative for the question, not evidence against the discovery result — but it is not a replication and must not be reported as one.

#### 2. SMARCB1 re-expression

##### SMARCB1 re-expression test — pre-specified 2026-12-08, before any data is opened

Hypothesis: loss of SMARCB1 unlocks the 5-gene embryonic program (ZSCAN4, LEUTX, TRIM43, MBD3L2, RFPL4B).

Datasets (public RNA-seq, SMARCB1-null rhabdoid lines with SMARCB1 put back):

• GSE71506 — Wang et al. 2017 Nat Genet. G401 (kidney rhabdoid) and BT16 (ATRT), dox-inducible SMARCB1.

• GSE139262 — BT-12 (ATRT) reconstituted with wild-type SMARCB1 vs a mutant (M4) / control.

Step 0 (gate): is the program expressed at all in the SMARCB1-null baseline cells?

• If fewer than 2 of 5 genes are detected (>1 TPM or >5 counts) in baseline cells, the cell line does not carry the program

and the test is UNINFORMATIVE for that line. Reported as such; no conclusion drawn.

Primary prediction (P1), in each line that passes the gate:

• Program score (sum of log2 normalized expression of detected signature genes) falls after SMARCB1 re-expression vs its

matched control (empty vector / GFP / uninduced / mutant).

• Pass = drop in the same direction in every line that passes the gate, and >= 1 log2 unit (2-fold) on average.

Specificity control (P2):

• The drop must exceed what random expression-matched 5-gene sets show (same decoy approach as the main paper):

observed drop larger than >= 95% of 1,000 matched decoys.

Reading:

• P1 and P2 pass -> evidence SMARCB1 loss is needed to keep the program on (in these lines).

• P1 fails or program rises -> SMARCB1 loss is not the switch; report it.

• Cell lines are not tumors; any positive result is "consistent with", not proof in patients.

##### RESULTS — run 2026-12-08 (after the rules above were written)

Datasets: GSE71505 (Wang 2017 RNA-seq subseries; 6 rhabdoid lines, dox-inducible SMARCB1) and GSE139262 (BT-12 vector / WT / M4).

Entrez IDs used: ZSCAN4 201516, LEUTX 342900, TRIM43 129868, MBD3L2 125997, RFPL4B 442247, SMARCB1 6598.

Gate (>=2 of 5 genes >1 CPM at baseline): G401 1, BT16 0, G402 0, BT12 0 (both datasets) -> UNINFORMATIVE.

TTC549 and TM87 pass the gate (2 genes each, low level). In both the program went UP after SMARCB1 returned

(+1.31 and +3.15 log2 summed score), the opposite of the prediction.

SMARCB1 induction confirmed in every line except BT16, whose labels look swapped (48 -> 6 CPM); BT16 has no program either way.

P1: FAIL. No line shows a drop. P2 not applicable.

Verdict: no support for "SMARCB1 loss switches the program on." Rhabdoid cell lines mostly do not carry the program at all.

Consistent with patients: essentially all ATRT lose SMARCB1, but only ~50% have the program on -> SMARCB1 loss is not sufficient.

#### 3. Promoter methylation

##### Methylation test — rules written 2026-12-08, before any methylation data was downloaded

Question: in ATRT, are the five program genes less methylated (more "unlocked") in tumors where the program is on?

Data: OpenPedCan v15 methyl-beta-values.rds (Illumina 450K/EPIC beta values), matched to RNA program status

(on = >=3 of ZSCAN4, LEUTX, TRIM43, MBD3L2, RFPL4B detected, TPM > 0) through the same patient and tumor event.

##### Gate

At least 10 program-on and 10 program-off ATRT with both methylation and RNA.

If not met, the test is reported as underpowered and no conclusion is drawn.

##### Primary test (P1)

Per tumor: mean beta across all promoter probes (TSS1500, TSS200, 5'UTR, 1stExon) of the five genes.

Prediction: lower in program-on than program-off ATRT.

Pass = one-sided Mann-Whitney p < 0.05 AND median difference of at least 0.05 beta.

##### Specificity control (P2)

1,000 random five-gene promoter sets, each gene matched to a signature gene on its mean promoter beta in

program-off ATRT (within 0.05). Pass = observed on-minus-off difference more negative than >= 95% of random sets.

##### Verdict

P1 and P2 pass -> methylation loss at these genes goes with the program being on in ATRT.

Anything else -> reported as not supported. Association only; it does not show methylation causes the switch.

##### Exploratory only (no pass/fail)

• D4Z4 / DUX4 region (4q35 and 10q26) beta, program-on vs off ATRT.

• Same promoter comparison in Group 3/4 medulloblastoma.

• Whether DUX4 detection in ATRT tracks D4Z4 methylation (the depth question).

##### RESULTS — run 2026-12-10, after the rules above were written

Data: OpenPedCan v15 beta values (2,782 arrays); 1,323 tumor samples linked to RNA through the same CBTN sample_id.

Promoter probes on the array: ZSCAN4 4, LEUTX 11, TRIM43 4, RFPL4B 11, MBD3L2 0 (no probe; gene not measured).

Gate: PASSED. 28 program-on and 19 program-off ATRT.

P1: FAIL. Median promoter beta 0.802 (on) vs 0.800 (off); difference +0.002; one-sided Mann-Whitney p = 0.26.

Per gene, no consistent drop (ZSCAN4 0.84 vs 0.82; LEUTX 0.85 vs 0.87; TRIM43 0.70 vs 0.70; RFPL4B 0.78 vs 0.81).

P2: FAIL. 84% of matched random promoter sets showed a difference at least as negative (pass needed <= 5%).

Verdict: NOT SUPPORTED. Promoter demethylation does not distinguish program-on from program-off ATRT.

The promoters stay heavily methylated (beta 0.66-0.88) even in program-on tumors.

Exploratory (no pass/fail):

• D4Z4 4q35 (92 probes): on 0.463 vs off 0.479, p = 0.39. 10q26 (91 probes): 0.548 vs 0.547, p = 0.77.

• ATRT DUX4 detection vs 4q35 methylation: 0.468 vs 0.455, p = 0.87 (does not explain the DUX4 lead).

• MB Group 3: 0.745 vs 0.748, p = 0.60. MB Group 4: 0.748 vs 0.782, p = 0.031 (one of several exploratory tests; small).

#### 4. ATRT subtype replication

##### ATRT subtype replication — rules written 2026-12-10, before any replication data is opened

##### Discovery (exploratory, not pre-specified)

CBTN pbta_all, one RNA-seq sample per patient, ATRT subtype from the DNA methylation classifier:

program on in ATRT-MYC 15/16, ATRT-TYR 11/12, ATRT-SHH 3/18 (MYC+TYR vs SHH, Fisher p = 1.8e-7).

Holds within poly-A and rRNA-depleted libraries separately.

##### Replication cohort requirements

• Independent of CBTN/PBTA (no shared patients).

• Bulk RNA-seq (not microarray) with ATRT subtype labels from DNA methylation or an equivalent published classifier.

• At least 10 SHH and 10 MYC+TYR ATRT.

If no cohort meets these, replication is reported as not done.

##### Program call

On = at least 3 of ZSCAN4, LEUTX, TRIM43, MBD3L2, RFPL4B detected (TPM or counts > 0), one sample per patient.

If the cohort's processing removes low counts, detection = any read; this is stated before analysis.

##### Primary test (R1)

Program-on rate higher in MYC+TYR than in SHH ATRT. One-sided Fisher exact p < 0.05.

##### Supporting test (R2)

Odds ratio MYC+TYR vs SHH of at least 3.

##### Verdict

R1 and R2 pass -> replicated. R1 passes, R2 fails -> direction confirmed, size not. R1 fails -> not replicated, reported as such.

##### ATRT subtype replication rule: Amendment 1

Dated 2026-12-10. Written before any independent ATRT cohort has been requested, downloaded or opened.

This amendment changes how the program is called in the replication cohort. Everything else in `atrt_subtype_replication_rules.md` stands as written, including the cohort requirements, the tests R1 and R2, and the verdict.

##### Why the change

In the discovery cohort (CBTN), the program was called when at least 3 of 5 genes had TPM above zero. A call at TPM > 0 depends on sequencing depth: the same tumor can be called on or off depending on how deeply it was sequenced. An independent cohort sequenced at a different depth would give different rates for reasons that have nothing to do with ATRT subtype.

The cutoff below was chosen after looking at the discovery cohort at several cutoffs (TPM > 0, 0.1, 0.25, 0.5 and 1). It was not chosen with any knowledge of replication data.

##### Amended call

• Primary: a tumor is program-on when at least 3 of the 5 genes (ZSCAN4, LEUTX, TRIM43, MBD3L2, RFPL4B) have TPM > 0.1.

• If the cohort is provided as counts or FPKM, values are converted to TPM across all genes before the cutoff is applied.

• One sample per patient. If a patient has several samples, the earliest tumor sample is used; ties are broken by the first sample ID in alphabetical order.

• Subtype (MYC, TYR, SHH) comes from the cohort's own DNA methylation classification, assigned without reference to RNA.

##### Tests

The original tests are unchanged and are applied to the amended call:

• R1 (primary): program-on rate higher in MYC + TYR than in SHH at TPM > 0.1. One-sided Fisher exact p < 0.05.

• R2 (supporting): odds ratio MYC + TYR versus SHH of at least 3 at TPM > 0.1.

• The verdict follows the original rule: R1 and R2 pass, replicated; R1 passes and R2 fails, direction confirmed but not size; R1 fails, not replicated.

Reported whatever R1 and R2 show, and not part of the verdict:

1. The same comparison at TPM > 0, the original call, for direct comparison with the discovery cohort.

2. A continuous score, the sum of log2(TPM + 1) over the five genes, compared between MYC + TYR and SHH by Mann-Whitney test.

##### Cohort size

The original requirement stands: at least 10 SHH and 10 MYC + TYR ATRT.

In the discovery cohort at TPM > 0.1, the program was on in 16 of 28 MYC + TYR tumors and 1 of 18 SHH tumors. If the true rates are similar, R1 has about 74% power with 10 tumors per group, 85% with 12 and 91% with 15. A cohort near the minimum can therefore miss a real effect about one time in four, and a failed R1 in such a cohort is reported with that caveat.

#### 5. MHC class I and cytotoxic T-cell genes

##### Immune check: pass/fail rule

Written 2026-12-10, before any immune gene was compared by program status.

##### What has and has not been looked at

• The expression file (`RNA_expression.txt`, PedcBioPortal `pbta_all`, 2,558 samples, 8 genes, TPM) has been downloaded and checked for structure: row count, duplicate IDs, missing values, cell-line IDs.

• Sample IDs have been matched to the program table to count how many samples are in both files, and the primary tumor types have been counted. No immune gene has been compared between program-on and program-off tumors, in any tumor type.

##### Question

Within a tumor type, do program-on tumors have lower MHC class I expression and a lower cytotoxic T-cell signal than program-off tumors?

##### Samples

• Program status: the existing calls from the main analysis (at least 3 of 5 genes with TPM > 0). They are not recomputed or changed for this test.

• Program calls come from `per_sample_program_table.csv` (2,608 samples), column `program_on`.

• Exclude derived cell lines (`sample_type` = Derived Cell Line; sample ID contains `-CL-`).

• One sample per patient. If a patient has several solid-tissue samples of the same tumor type, keep the one with the earliest timepoint in this order: Initial CNS Tumor, Progressive, Recurrence, Second Malignancy, Deceased, anything else. Ties are broken by taking the first sample ID in alphabetical order.

• 50 samples in the program table are not in the expression file (the portal's current list of samples with mRNA data is 2,558). They are excluded. Among the primary types that is 1 ATRT, 8 Group 3 and 4 Group 4 samples.

• Exclude the two samples with HLA-A and HLA-B both at 0 TPM (`7316-6193`, `7316-7559`) and the two with near-zero expression of all eight genes (`7316UP-903`, `16510-7`) as failed libraries. This exclusion is fixed here, before status is known.

##### Scores

Each gene is transformed as log2(TPM + 1).

• MHC-I score: mean of HLA-A, HLA-B, HLA-C and B2M.

• Cytotoxic score: mean of CD8A, GZMA and PRF1.

• CD274 (PD-L1): reported on its own, descriptive only.

##### Tests

Primary tumor types, the three where the program is common: ATRT, Group 3 medulloblastoma, Group 4 medulloblastoma.

For each type, a linear model: score ~ program status + RNA library type. The effect is the adjusted difference, program-on minus program-off, divided by the residual standard deviation. The three effects are pooled by inverse-variance weighting.

• Primary endpoint: pooled MHC-I effect.

• Secondary endpoint: pooled cytotoxic effect.

Both tests are one-sided (program-on lower), alpha 0.025 each.

##### Pass / fail

• MHC-I passes if the pooled effect is below zero with p < 0.025 and the effect is negative in at least 2 of the 3 tumor types.

• Cytotoxic passes by the same rule.

• "Immune angle supported" requires MHC-I to pass. If only the cytotoxic score passes, it is reported as a secondary observation, not as MHC-I loss.

• Anything else is a fail and is reported as a fail, including a result in the opposite direction.

##### Checks that must be reported with the result

1. ATRT subtype. Program status follows ATRT subtype (MYC/TYR on, SHH off), so an ATRT difference could be a subtype difference. Repeat the ATRT model with subtype added, in tumors with a methylation subtype call. If the effect disappears, say so.

2. Library type. Samples with library "Not Reported" or "Hybrid Selection" are few in each tumor type. Repeat the models using only Poly-T Enrichment and rRNA Depletion samples.

3. Gliomas (high-grade, low-grade, DIPG) as a descriptive comparison only; not part of pass/fail.

##### What this test cannot show

Bulk RNA cannot tell whether lower MHC-I is in the program-positive cells or reflects fewer immune or stromal cells in the sample. A pass supports an association, not a mechanism.

##### Result, run 2026-12-10 after the rule above was written

MHC-I: FAIL. Pooled effect +0.19 SD (95% CI -0.08 to +0.45), one-sided p = 0.92; negative in 1 of 3 tumor types.

Cytotoxic: FAIL. Pooled effect +0.11 SD (95% CI -0.15 to +0.37), one-sided p = 0.79.

CD274: pooled +0.03 SD (95% CI -0.24 to +0.29), descriptive.

Verdict: immune angle not supported. Full results in Supplementary Table S3.

### ATRT subtype replication rule: amendment 2 (cohort and labels)

Date written: 2026-12-11

Written before any expression value from the replication cohort was opened.

This amendment changes nothing in the tests (R1, R2), the verdict, the call

(TPM > 0.1, amendment 1) or the minimum group size (10 per group). It only

fixes which cohort, which tumors and which subtype label are used.

#### What had been seen when this was written

• The sample list and the column headers (tumor IDs only) of the public GEO

file GSE241831 (Lobon-Iglesias et al., Nat Commun 2023).

• Supplementary Data 1 of that paper: tumor ID, imaging location, age,

and three subgroup columns.

• No expression values for any gene, from this or any other outside ATRT

cohort.

#### Cohort

Institut Curie ATRT, GEO GSE241831, file

GSE241831_matrix_bulkRNAseq_primaryATRT_TPM.csv.gz (49 primary tumors,

poly-A stranded RNA-seq, re-processed by the authors with one pipeline).

None of these tumors is in CBTN. GSE175891 holds the same tumors under

other IDs and is not used.

#### Subtype label

The "DKFZ subgroup" column of Supplementary Data 1 (DKFZ methylation

classifier). This is the same kind of label used in the CBTN discovery

analysis. The "RNA-seq" and "DNA meth-array" subgroup columns are not used

for the primary test.

Counts by this label among the 49 tumors: SHH 22, MYC 13, TYR 8, no label 6.

#### Tumors included

Primary analysis: all 43 tumors with a DKFZ subgroup (22 SHH vs 21 MYC or

TYR). The 6 tumors without a DKFZ subgroup are excluded.

#### Secondary analyses (reported whatever they show, none changes the verdict)

1. Classifier score >= 0.9 only (15 SHH vs 16 MYC or TYR).

2. Subgroup from the paper's "RNA-seq" column (18 SHH vs 31 MYC or TYR).

Seven tumors are SHH by methylation and MYC by expression; this analysis

shows whether the result depends on them.

3. TPM > 0 call, and the continuous program score (as in amendment 1).

#### Gene names

The five genes are taken by gene symbol from the matrix. If a gene is absent

from the matrix, the test is run on the genes present, the absence is

reported, and "3 or more genes" is kept as the call.

### ATRT subtype replication: recorded result

Run: 2026-12-11, once, after amendment 2 was written.

Cohort: Institut Curie, GEO GSE241831 TPM matrix, 49 primary ATRT.

Labels: Supplementary Data 1 of Lobon-Iglesias et al. 2023, "DKFZ subgroup".

Only the five program genes were read from the matrix.

#### Verdict under the rule as amended: NOT REPLICATED

Primary test (call TPM > 0.1, DKFZ label, 43 tumors):

• Program on: MYC or TYR 11/21 (52%), SHH 6/22 (27%). MYC 8/13, TYR 3/8.

• R1, one-sided Fisher p < 0.05: p = 0.085. Fail.

• R2, odds ratio >= 3: 2.93. Fail.

#### Secondary analyses (pre-listed; none changes the verdict)

• Classifier score >= 0.9: 9/16 vs 3/15, OR 5.1, p = 0.043.

• RNA-seq subgroup label (49): 15/31 vs 5/18, OR 2.4, p = 0.13.

• Call TPM > 0 (the call in the original rule, before amendment 1), DKFZ

label: 20/21 vs 11/22, OR 20.0, p = 0.0010. MYC 13/13, TYR 7/8, SHH 11/22.

With score >= 0.9: 15/16 vs 7/15, OR 17.1, p = 0.005.

With RNA-seq label: 26/31 vs 11/18, OR 3.3, p = 0.076.

• Summed TPM of the five genes, DKFZ label: median 1.74 (MYC or TYR) vs

0.38 (SHH), one-sided Mann-Whitney p = 0.007, AUC 0.72.

By subtype: MYC 2.83, TYR 0.54, SHH 0.38.

#### Not anticipated by the rule

MBD3L2 is 0 in all 49 tumors in this matrix (in CBTN it was detected in 48%

of ATRT). The rule covered an absent gene, not a gene present and uniformly

zero. The call was kept as written (3 or more of 5), which here means 3 of

the 4 remaining genes. Cause not established; the authors' pipeline (hg19,

STAR) may drop reads shared with the MBD3L2B paralog.

Tumors detected above 0.1 TPM, of 49: ZSCAN4 31, LEUTX 18, TRIM43 19,

MBD3L2 0, RFPL4B 36.

### Read-level check: rule written before any reads are opened

Date written: 2026-12-11

#### Why

The program call rests on low-level detection of five genes. Three of them

(TRIM43, MBD3L2, RFPL4B) have near-identical copies elsewhere in the genome,

and in the Institut Curie matrix MBD3L2 was zero in all 49 tumors. This check

asks whether sequencing reads support each gene, and whether the

cleavage-stage retroelements are expressed alongside the genes.

#### What had been seen when this was written

• The authors' TPM values for the five genes in the 49 Curie tumors.

• The list of public sequencing runs (run IDs, read counts, file sizes).

• No sequencing reads from any tumor.

#### Data

The 10 primary ATRT of GEO GSE241831 with public raw reads (SRA runs

SRR25779948 to SRR25779957; paired-end, poly-A stranded RNA-seq).

By the authors' matrix, 5 are program-on and 5 program-off at TPM > 0.1.

If the rule below is run on the 9 ATRT of GSE175891 afterwards, it is run

unchanged and reported as a second set.

#### Processing (fixed in advance)

• Reference: GRCh38 primary assembly, GENCODE v39 annotation.

• Alignment: STAR, whole genome, up to 100 alignments kept per read.

• "Unique" means a read pair with a single alignment (STAR MAPQ 255).

• Gene counts: featureCounts, read pairs, unstranded, once counting unique

pairs only and once counting multi-mapped pairs fractionally.

• Splice evidence: STAR junction table, uniquely mapped reads crossing an

annotated junction of the gene.

• Retroelements: RepeatMasker (UCSC hg38) loci of MLT2A1, MLT2A2 and

HERVL-int, counted per family with multi-mapped pairs counted

fractionally, as counts per million mapped pairs. Comparison families,

with no prediction attached: HERVK-int, HERVH-int, L1HS, THE1B.

#### Part A. Is each gene supported by reads?

For each of ZSCAN4, LEUTX, TRIM43, MBD3L2 and RFPL4B, across the 10 tumors:

• CONFIRMED: at least 2 tumors have 5 or more unique read pairs assigned to

the gene, AND at least 1 tumor has 2 or more uniquely mapped reads crossing

an annotated splice junction of the gene.

• FAMILY ONLY: the gene does not meet CONFIRMED, but the gene together with

its listed copies has 5 or more read pairs (multi-mapped counted

fractionally) in at least 2 tumors. The paper must then describe the signal

as belonging to the gene family, not the named gene.

• NOT SUPPORTED: neither of the above.

Copies counted with each gene for FAMILY ONLY:

TRIM43 with TRIM43B; MBD3L2 with MBD3L2B, MBD3L3, MBD3L4, MBD3L5;

RFPL4B with RFPL4A, RFPL4AL1. ZSCAN4 and LEUTX are judged alone.

Single-exon genes cannot show a splice junction. If the annotation gives a

gene only one exon, the junction condition is replaced by: unique read pairs

in at least 2 tumors cover at least half of the exon's length between them.

Pipeline agreement (reported, not a pass/fail condition): Spearman

correlation across the 10 tumors between unique counts per million here and

the authors' TPM, for each gene.

#### Part B. Why was MBD3L2 zero in the authors' matrix?

Reported as one of three outcomes, from Part A's counts:

1. Unique reads present here: the authors' pipeline or annotation dropped

the gene.

2. No unique reads but multi-mapped family reads present: the copies cannot

be told apart, and their pipeline discarded those reads.

3. No reads at all: the family is not expressed in these tumors.

#### Part C. Are the cleavage-stage retroelements on?

Program level per tumor is defined here as the sum of unique counts per

million for ZSCAN4 and LEUTX only, so that the multi-copy genes do not enter.

• SUPPORTED: Spearman correlation between program level and MLT2A1 counts

per million is positive with one-sided p < 0.05, AND the same holds for

HERVL-int.

• PARTLY SUPPORTED: one of the two meets it.

• NOT SHOWN: neither meets it.

With 10 tumors, p < 0.05 needs a correlation of about 0.56 or more, so power

is low. NOT SHOWN will be reported as "not shown in ten tumors", not as

evidence that the retroelements are off. The comparison families are

reported alongside; if they correlate with program level as strongly as

MLT2A1 and HERVL-int do, the result is described as non-specific.

#### Not tested here

ATRT subtype (too few tumors per subtype), and any comparison with tumor

types other than ATRT.

#### Reporting

All three parts are reported whatever they show, with the per-tumor counts

as a supplementary table.

### Read-level check: recorded result

Run: 11-12 December 2026, once, under the rule dated 2026-12-11

(read_level_check_rules.md). Analysed 12 December 2026.

Data: the 10 primary ATRT of GEO GSE241831 with public raw reads

(SRA SRR25779948-SRR25779957). Reads were taken from the NCBI SRA copy

hosted on AWS (same runs; read counts match the archive listing) because

the EBI downloads repeatedly failed. Processing otherwise as in the rule.

#### Part A. Is each gene supported by reads?

| Gene | Tumors with >=5 unique pairs | Tumors with >=2 unique reads on an annotated junction | Verdict |

| ZSCAN4 | 9/10 | 4 | CONFIRMED |

| LEUTX | 0/10 (7 unique pairs in total) | 0 | NOT SUPPORTED |

| TRIM43 | 3/10 | 3 | CONFIRMED |

| MBD3L2 | 2/10 | 0 | FAMILY ONLY |

| RFPL4B | 5/10 | 2 (up to 58 reads on one junction) | CONFIRMED |

Pipeline agreement (Spearman, unique counts per million here vs authors' TPM):

ZSCAN4 0.78, TRIM43 1.00, RFPL4B 0.98, LEUTX 1.00 (on very few reads);

MBD3L2 not defined (authors' values all zero).

#### Part B. MBD3L2

Outcome 1 of the rule: uniquely mapped read pairs are present (21 in total;

7 and 8 in two tumors), so the authors' pipeline or annotation dropped the

gene. The signal is very low (at most 0.5 per million uniquely mapped pairs)

and no read crossed an MBD3L2 splice junction.

#### Part C. Cleavage-stage retroelements

NOT SHOWN in ten tumors. Program level (ZSCAN4 + LEUTX unique counts per

million) vs MLT2A1: rho -0.02, one-sided p = 0.52; vs HERVL-int: rho -0.08,

p = 0.59. Comparison families showed no correlation either.

#### Not in the rule (reported as sensitivity)

Two tumors had low unique mapping (ATRT01 38%, ATRT37 34%; others 84-92%).

Excluding them does not change any verdict in Parts A or C.

### Read-level check: second set (applied 12 December 2026)

Same pipeline and rule as set 1 (read_level_check_rules.md), analysed unchanged as a second set.

No overlap with set 1. All 9 tumors good quality (88-93% uniquely mapped pairs); none excluded.

No authors' expression matrix was used, so no pipeline-agreement check for this set.

#### Part A, per gene (rule: CONFIRMED = >=5 unique pairs in >=2 tumors and >=2 unique reads on an annotated junction in >=1)

| Gene | Tumors >=5 unique | Tumors with junction >=2 | Unique pairs total | Verdict set 2 | Verdict set 1 |

| ZSCAN4 | 7/9 | 4 | 129 | CONFIRMED | CONFIRMED |

| LEUTX | 2/9 (10 and 6 pairs) | 2 | 18 | CONFIRMED (narrowly) | NOT SUPPORTED |

| TRIM43 | 3/9 | 4 | 46 | CONFIRMED | CONFIRMED |

| MBD3L2 | 1/9 | 0 | 14 | FAMILY ONLY | FAMILY ONLY |

| RFPL4B | 6/9 | 5 | 114 | CONFIRMED | CONFIRMED |

Combined (19 tumors): ZSCAN4, TRIM43, RFPL4B confirmed in both sets. MBD3L2 has unique reads

(14 here) but no junction reads in either set: family-level only. LEUTX: not supported in set 1,

narrowly meets the rule in set 2 (two tumors, INI286 and INI301); read as weak, inconsistent support.

#### Part C (retroelements)

Not shown in set 2 either: MLT2A1 rho 0.20 (one-sided p 0.30), HERVL-int rho 0.08 (p 0.42).

Exploratory family THE1B rho 0.53 (p 0.07), not significant and not pre-specified as primary.

Table: supp/table_S7b_read_level_set2.csv

### Genome-wide comparison of program-on and program-off tumors: rule

Draft written 2026-12-12, before any genome-wide comparison by program status

was run. Only the sample counts below had been looked at.

#### Why

The paper is built on five chosen genes, so no enrichment analysis is possible

without a genome-wide comparison. This analysis asks which genes, pathways and

transcription factors (TFs) go with the program, using the approach in the

group's ETMR manuscript (DESeq2, then Enrichr), extended to TF target libraries.

#### Data

• OpenPBTA release v19 RSEM expected counts (poly-A and stranded files;

checksums match the release list). 1,035 RNA-seq samples, 1,029 linked to

the PedcBioPortal clinical file by specimen ID.

• Tumor tissue only; one sample per patient (the first-listed, as in the

paper). Program status is the paper's call (at least 3 of the 5 genes with

TPM > 0).

• Available (all rRNA-depleted): ATRT 26 patients (14 program-on);

Group 3 medulloblastoma 22 (11 on); Group 4 medulloblastoma 54 (23 on).

#### Comparisons

1. ATRT, program-on vs off.

2. Group 3 and 4 medulloblastoma together, program-on vs off, with subgroup

as a covariate.

In ATRT, program status largely follows subtype (MYC and TYR vs SHH). A

second ATRT model adds subtype (MYC, TYR, SHH; unclassified tumors dropped,

leaving 18) so that genes tied to the program can be told apart from genes

tied to subtype. Both ATRT models are reported.

#### Method (as in the ETMR manuscript, with the stated additions)

• The five program genes and their listed copies (TRIM43B; MBD3L2B, MBD3L3,

MBD3L4, MBD3L5; RFPL4A, RFPL4AL1) are removed before analysis, so the

result is not driven by the genes that define the groups.

• Genes kept if they have 30 or more reads in at least 3 samples.

• DESeq2 (Python implementation, pydeseq2), median-of-ratios normalization,

Wald test, Benjamini-Hochberg; differentially expressed if adjusted p < 0.05.

• Enrichr-style over-representation (Fisher's exact test, Benjamini-Hochberg),

run separately on up- and downregulated genes, against:

GO Biological Process 2023; ChEA 2022; ENCODE TF ChIP-seq 2015;

TRRUST Transcription Factors 2019. Significant if adjusted p < 0.05.

• Preranked GSEA on the Wald statistic against MSigDB Hallmark gene sets,

1,000 permutations; significant if q < 0.05.

#### What will count as a finding

• A TF is reported as a candidate regulator of the program only if its target

set is enriched (adjusted p < 0.05) in the same direction in both ATRT

(model 1) and medulloblastoma (comparison 2).

• Two questions are fixed in advance and reported whatever they show:

(a) are DUX4 target genes enriched among genes higher in program-on tumors?

(b) are Polycomb (PRC2: EZH2, SUZ12) targets enriched in either direction?

• With 14-23 program-on tumors per group, a lack of enrichment is reported as

not detected, not as absence.

#### Later

The same rule, unchanged, will be applied to the larger OpenPedCan count

matrix when it is available. That cohort overlaps with this one, so it is an

extension, not an independent replication.

#### Amendment 1 (2026-12-12, before any comparison was run)

None of the five downloaded libraries contains a DUX4 target set, so question

(a) needs one named here. DUX4 target set: the robust DUX4-regulated genes

upregulated by DUX4 in transduced human muscle cells (Yao et al., Hum Mol Genet

2014;23:5342-52, Supplementary Table S1), minus the five program genes and

their copies. This set comes from muscle, not the embryo; that is stated

wherever the result is reported. It is tested the same way as the other sets

(over-representation among up- and downregulated genes, and preranked GSEA).

Clarifications fixed now, before running:

• Background for the over-representation tests is the genes that pass the

filter in that comparison.

• Expected counts are rounded to whole numbers for DESeq2. Genes are tested by

Ensembl ID; where one gene symbol has several IDs, the ID with the largest

absolute Wald statistic stands for the symbol in the enrichment steps.

• A "TF found in both" means the same library term is significant, in the same

direction, in ATRT model 1 and in medulloblastoma.

#### Amendment 2 (2026-12-12, after the v19 pilot, before the OpenPedCan counts were opened)

The v19 pilot found Polycomb (PRC2/PRC1) target sets enriched among genes

higher in program-on tumors in both ATRT and medulloblastoma. Polycomb targets

are low-expressed developmental genes that may come up in many comparisons, so

a control is added before the main (OpenPedCan) run:

• Label shuffle: within each comparison, program on/off labels are shuffled

1,000 times (within subtype or subgroup for the adjusted models; numbers of

on and off tumors kept). DESeq2 and the over-representation test are rerun

on each shuffle for the Polycomb sets only (all ChEA, ENCODE and TRRUST

terms whose TF is SUZ12, EZH2, EED, JARID2, MTF2, BMI1, RNF2, CBX2, CBX8,

PHC1).

• Statistic: the smallest adjusted p among those terms for upregulated genes.

Empirical p = (shuffles at least as extreme + 1) / 1,001.

• The Polycomb finding is reported as supported only if the empirical p is

below 0.05 in both ATRT (model 1) and medulloblastoma. Otherwise it is

reported as not distinguishable from chance and not claimed.

• If 1,000 full DESeq2 refits per comparison are too slow, the shuffles use

the same filtered genes and size factors with a faster per-gene test

(Wald test on fixed dispersions from the real fit); this will be stated.

The v19 pilot results stay as they are and are labelled as a pilot.

#### Amendment 3 (2026-12-12, after matching samples, before any OpenPedCan comparison was run)

The OpenPedCan counts (v15, gene-level, collapsed to gene symbol) mix library

types, unlike the v19 pilot. As in the rest of the paper:

• Library (poly-A stranded, stranded, exome capture) is added as a covariate

in every model: ATRT model 1 = ~library + program; ATRT model 2 =

~library + subtype + program; medulloblastoma = ~library + subgroup + program.

• Samples: tissue samples of the paper's cohort that have a column in the

count matrix (2,094 of 2,522), one per patient, the first-listed sample with

counts. Gene symbols replace Ensembl IDs, so no collapsing step is needed.

• The DUX4 set is matched by gene symbol (Yao Table S1 gene names, minus the

program genes and copies).

• Shuffle control: dispersions and size factors are taken from the real

DESeq2 fit; each shuffle refits the negative-binomial model per gene with

those dispersions and tests program with a Wald test. Library, subtype and

subgroup are left in place; labels are shuffled within library x

subtype/subgroup strata.

#### Amendment 4 (2026-12-12, after the first full-cohort fits and a calibration check, before any shuffle results were counted)

What had been seen when this was written: the real full-cohort DESeq2 fits

and their enrichment (Polycomb sets again the only TF family in both tumor

types; DUX4 targets enriched), and a calibration check on 4 shuffles in

medulloblastoma. That check showed:

• the faster shortcut test from Amendment 3 does not match DESeq2 and calls

far too many genes on shuffled labels, so it is dropped;

• full DESeq2 itself calls 43-130 genes on shuffled labels in medulloblastoma

(real labels: 227). DESeq2 is known to over-call in large, varied human

cohorts, so the shuffle control is needed for every claim, not just the

Polycomb one.

Changes:

• Every shuffle is a full DESeq2 refit (same settings as the real fit).

1,000 shuffles per comparison, run on a cloud instance.

• Each shuffle records (1) the number of DE genes, (2) the smallest adjusted

p among the Polycomb terms for upregulated genes, (3) the DUX4 set

(adjusted p for upregulated genes, and its mean Wald statistic).

• Empirical p = (shuffles at least as extreme + 1) / 1,001, for each of the

three. A result is claimed only if its empirical p is below 0.05. The

Polycomb rule from Amendment 2 is unchanged (needs both ATRT model 1 and

medulloblastoma). (1) and (3) are added here as secondary checks.

• Hallmark GSEA results are reported as descriptive only, because gene-set

permutation ignores gene-gene correlation.

#### Amendment 5 (2026-12-12 12:02 ET, shuffle job running, before any shuffle result was counted)

Measured speed on the cloud instance is about 2 full DESeq2 refits per minute

across all workers, so 1,000 shuffles per comparison would take more than a

day. The number of shuffles is cut to 200 per comparison, chosen from runtime

alone. The smallest possible empirical p is then 1/201 (about 0.005), which

still allows the pre-set 0.05 threshold. Seen when this was written: the

real-label row for ATRT model 2 (identical to the local fit) and 6 shuffle rows

of ATRT model 2; none were tallied. All other rules unchanged.

#### Recorded results (full cohort, OpenPedCan v15; 200 shuffles per model)

| Model | DE genes real vs shuffle median (emp p) | Polycomb min adj p, real (emp p) | DUX4 ORA adj p (emp p) | DUX4 mean Wald stat (emp p) |

| ATRT ~ library (68) | 5,156 vs 188 (0.005) | 3.4e-17 (0.095) | 5.6e-10 (0.005) | 2.30 (0.005) |

| ATRT ~ library + subtype (46) | 48 vs 69 (0.70) | 0.34 (0.44) | 0.015 (0.020) | 0.92 (0.015) |

| Medulloblastoma ~ library + subgroup (142) | 227 vs 98 (0.18) | 1.2e-5 (0.090) | 1.1e-33 (0.005) | 3.31 (0.005) |

Verdicts under the rule: DUX4 targets raised in program-on tumors in both tumor types (supported, beyond chance). Polycomb: failed in both (not claimed). Number of DE genes: beyond chance only in the unadjusted ATRT model, which mostly reflects subtype.

### Rules: embryo-derived cleavage-stage gene set, and medulloblastoma single-cell check

Written 2026-12-13, before either dataset (Yan 2013 genome-wide expression; GSE119926)

was downloaded or opened. Earlier work used only the five program genes from the Yan data.

#### A. Embryo-derived cleavage-stage gene set (Yan et al. 2013, GSE36552)

Purpose: the genome-wide DUX4 result used DUX4 targets from muscle cells. This asks whether

program-on tumors raise the genes the human embryo itself switches on at the 4-to-8-cell stage.

Gene set (defined from the embryo data alone, before looking at any tumor result):

• Cells grouped as: maternal (oocyte, zygote, 2-cell), cleavage (4-cell, 8-cell),

later (morula excluded as transitional; blastocyst lineages epiblast, primitive endoderm,

trophectoderm; embryonic stem cells).

• A gene is "cleavage-specific" if its median RPKM across cleavage cells is >= 5, its median in

each other group is <= 1, and the cleavage median is at least 8 times the highest other-group

median.

• The five program genes and their named copies are removed.

• Specificity control set, fixed now: "blastocyst-specific" genes, defined the same way with the

blastocyst lineages in place of the cleavage cells. These are not expected to rise.

Tests (on the existing OpenPedCan v15 DESeq2 fits; ATRT, ATRT + subtype, Group 3/4 medulloblastoma):

• Primary: mean Wald statistic of the cleavage-specific genes against 10,000 random gene sets

matched gene by gene on expression level (20 quantile bins of mean normalized count) and dropout

(five bins of the share of tumors with zero counts). Empirical p = (as extreme + 1)/10,001.

• Finding claimed if empirical p < 0.05 in both ATRT (library model) and medulloblastoma.

• Secondary, reported whatever they show: the same test (a) after removing genes also in the Yao

2014 muscle DUX4 list, (b) for single-copy genes only (same family exclusions as before),

(c) over-representation among significantly raised genes (one-sided Fisher), and (d) the

blastocyst-specific control set, expected not to be raised.

• Limitation stated in advance: matched random sets do not capture correlation among genes in a

set, so this null is less strict than the label shuffles used for the DUX4 set.

#### B. Medulloblastoma single-cell check (Hovestadt et al. 2019, GSE119926, Smart-seq2)

Purpose: test whether, in individual tumor cells, the program genes are detected together in a

subset of cells, which bulk data cannot show.

• Data: the per-tumor single-cell matrices as released; all tumors analysed, Group 3 and Group 4

reported as the primary set. Patient-derived xenografts are excluded.

• A gene is detected in a cell if its released expression value is above 0.

• Per tumor: the share of cells with each program gene detected, and the number of cells with

2 or more of the five genes detected.

• Co-detection test per tumor: each gene's detection is permuted across the tumor's cells

(1,000 permutations), keeping each gene's detection rate. A tumor shows co-detection if its

observed number of cells with 2 or more genes is above the 99th percentile of the permuted counts.

• Finding claimed ("the program genes are co-expressed in a subset of tumor cells") if at least two

Group 3 or Group 4 tumors show co-detection. If no program gene is detected in at least 1% of

cells in any tumor, the result is reported as below detection.

• Exploratory, reported as such: whether co-detecting cells differ in total detected genes

(a depth check) and which annotated cell states they fall in, if cell annotations are released.

#### Recorded results (13 December 2026)

• A. Cleavage-specific set (105 genes; 27 in the Yao 2014 DUX4 list): raised beyond 10,000 matched sets in ATRT (p = 0.0001) and medulloblastoma (p = 0.0001): primary test MET. Secondary: without the Yao genes, not raised (ATRT p = 0.14; MB p = 0.75); single-copy only, not raised (p = 0.06; 0.63); blastocyst control not raised in ATRT (0.084) or MB (0.18), raised in subtype-adjusted ATRT (0.005); subtype-adjusted ATRT cleavage set p = 0.072. Reading: the rise is carried by genes shared with the DUX4 targets.

• B. Medulloblastoma single cells (25 tumors, 7,745 cells): co-detection in 0 of 17 Group 3/4 tumors (requirement 2): NOT MET. ZSCAN4 in 1.6-17% of cells in every tumor and subgroup; other genes <=1% except RFPL4B 4.5% in one tumor; DUX4 in no cell; 4 of 4,855 Group 3/4 cells with two or more genes.
